# Coordinated responses of bacteriocytes and their symbionts to natural dietary shifts across an insect life cycle

**DOI:** 10.64898/2026.12.01.770471

**Authors:** Dustin T. Dial, Akin O. Aremu, Taylor A. Pearson, Corinne M. Stouthamer, Nathan P. Havill, Carol D. von Dohlen, Gaelen R. Burke

## Abstract

Intracellular bacterial symbionts enable many insects to exploit nutritionally imbalanced diets, but how these partnerships respond when hosts naturally alternate between contrasting feeding environments remains poorly understood. Such dietary shifts may alter how hosts and symbionts invest in nutrition, including changes in symbiont abundance, symbiont-bearing host cells, and gene expression in either partner. The Cooley spruce gall adelgid, *Adelges cooleyi*, alternates across generations between relatively nutrient-rich spruce gall parenchyma and nutrient-poor Douglas-fir needle phloem, and depends on nutritional endosymbionts *Vallotia* and *Gillettellia*. We predicted that the consortium would respond by adjusting investments into nutrient provisioning via changes in host and symbiont cell numbers and gene expression. Consistent with this prediction, symbiont expression of genes involved in essential amino acid and vitamin biosynthesis was stronger in needle-feeding insects. Needle-feeders also had more symbiont-bearing bacteriocytes and maintained a higher density of symbionts per unit body weight. However, during gall feeding, symbiont titer and insect mass increased, and both symbionts and bacteriocytes upregulated genes involved in protein synthesis. Host gene expression also shifted toward an investment in energy and amino acid metabolism in bacteriocytes of gall-feeders, but toward cell division, proliferation, differentiation, and signaling in needle-feeders. Together, these patterns suggest a model in which the comparatively favorable gall environment supports greater host and symbiont growth, while needle-feeding is associated with greater relative reliance on symbiont-mediated nutrient provisioning. These findings provide a physiological context for the hypothesis that fluctuating selection for nutritional provisioning across adelgid life cycles contributes to recurrent symbiont replacement.

## INTRODUCTION

Herbivorous insects exploit diverse plant foods, including leaves, roots, fruits, seeds, galls, xylem sap, and phloem sap, which differ substantially in nutritional composition. These diets are often deficient in essential amino acids (EAA), vitamins, and other nutrients that insects cannot synthesize. In many insects, nutritional gaps are filled by intracellular bacterial symbionts that reside within specialized insect cells called bacteriocytes. Like the ancient endosymbioses that ultimately gave rise to symbiotic organelles, long-term nutritional symbioses in insects involve extensive cellular and metabolic integration between partners (McCutcheon 2021; McCutcheon et al. 2024; Kaltenpoth et al. 2025). Often, owing to symbiont genome reduction and host-symbiont codependency, hosts compensate to restore lost metabolic or even core cellular functions of symbionts, thereby enabling regulatory control over symbiont function and proliferation (Husnik et al. 2013; Wilson and Duncan 2015; Bublitz et al. 2019; Whittle et al. 2021). Bacteriocytes have evolved many times independently across insect lineages, exhibiting striking diversity in their organization, shape, localization, number, and the types and ages of the symbionts they carry (Buchner 1965; Alarcón et al. 2022; Luan 2024; Dial et al. 2026). However, few studies have explored the dynamics of both bacteriocytes and symbionts as a coordinated system, and fewer still across changing environmental conditions, such as the utilization of different food sources over the course of their life cycles.

Plant-sap feeding insects exhibit a broad diversity of life cycles that can include unrelated host plants and large nutritional disparities, particularly for nitrogen-rich EAA and vitamins (Hansen and Moran 2014; Cornwallis et al. 2023; Russell et al. 2026). While feeding on nutrient-poor sap, selection can favor symbiont traits that improve host fecundity and host traits that maintain the symbionts on which they depend. However, nutritional needs and availability may vary within the lifespan of an individual or over the course of multiple generations, potentially altering selection on symbiont nutritional contributions. Over evolutionary timescales, dietary shifts that reduce dependence on symbiont-provided nutrients can be associated with the loss of symbiont biosynthetic capabilities or the elimination of symbionts entirely (van Ham et al. 2003; Bennett and Moran 2013; von Dohlen et al. 2017; Bell-Roberts et al. 2019; Dial et al. 2022; Hansen et al. 2024; Michalik et al. 2026; Choi et al. 2026). Furthermore, fluctuations in dietary content have been linked to several aspects of host-symbiont plasticity, including adjustments to symbiont titer and bacteriocyte number, changes in gene expression, and shifts in host DNA methylation (Wilkinson et al. 2007; Liu et al. 2016; Colella et al. 2018; Dohyup Kim et al. 2018; Ribeiro Lopes et al. 2022). These have been studied primarily in pea aphids and their obligate endosymbiont *Buchnera*, although other systems are gradually being explored (Liu et al. 2020; Carvalho et al. 2025; Reddy et al. 2026). While these studies have provided valuable insights, few have comprehensively measured most or all of these responses within the same individuals, and findings are largely based on controlled laboratory experiments rather than natural environmental variation.

Adelgids are close relatives of aphids and phylloxerans and make up a small family of about 70 species and two genera (Havill et al. 2007; Havill and Foottit 2007; Dial et al. 2023). Adelgids are ideal for studying the effects of fluctuating nutrition on the evolution of nutritional symbioses and regulatory control because their gall-feeding and needle-feeding generations experience contrasting nutritional environments without intervening sexual reproduction (Fig. 1). Half of the multigenerational life cycle is spent on spruce (*Picea* spp.), where the insect develops inside of a gall and taps nutrient-rich parenchyma cells. The other half is spent on an alternate conifer, where most species feed upon comparatively nutrient-poor phloem sap from needles or bark. Across the family, adelgids host an unusually diverse array of dual-obligate bacterial symbionts (von Dohlen et al. 2017; Toenshoff, Gruber, et al. 2012; Toenshoff, Penz, et al. 2012; Toenshoff et al. 2014). Despite numerous gains and losses of symbionts, an emerging pattern is that both symbionts cumulatively possess genes to synthesize all of the EAAs with small contributions from host gene products (Weglarz et al. 2018; Dial et al. 2022). We hypothesize that the nutritional shifts that different adelgid generations experience at each stage of their life cycle will correspond to differing investments in nutrient provisioning, particularly in changes to bacteriocyte and symbiont cell numbers and gene activities.

**Figure 1.**
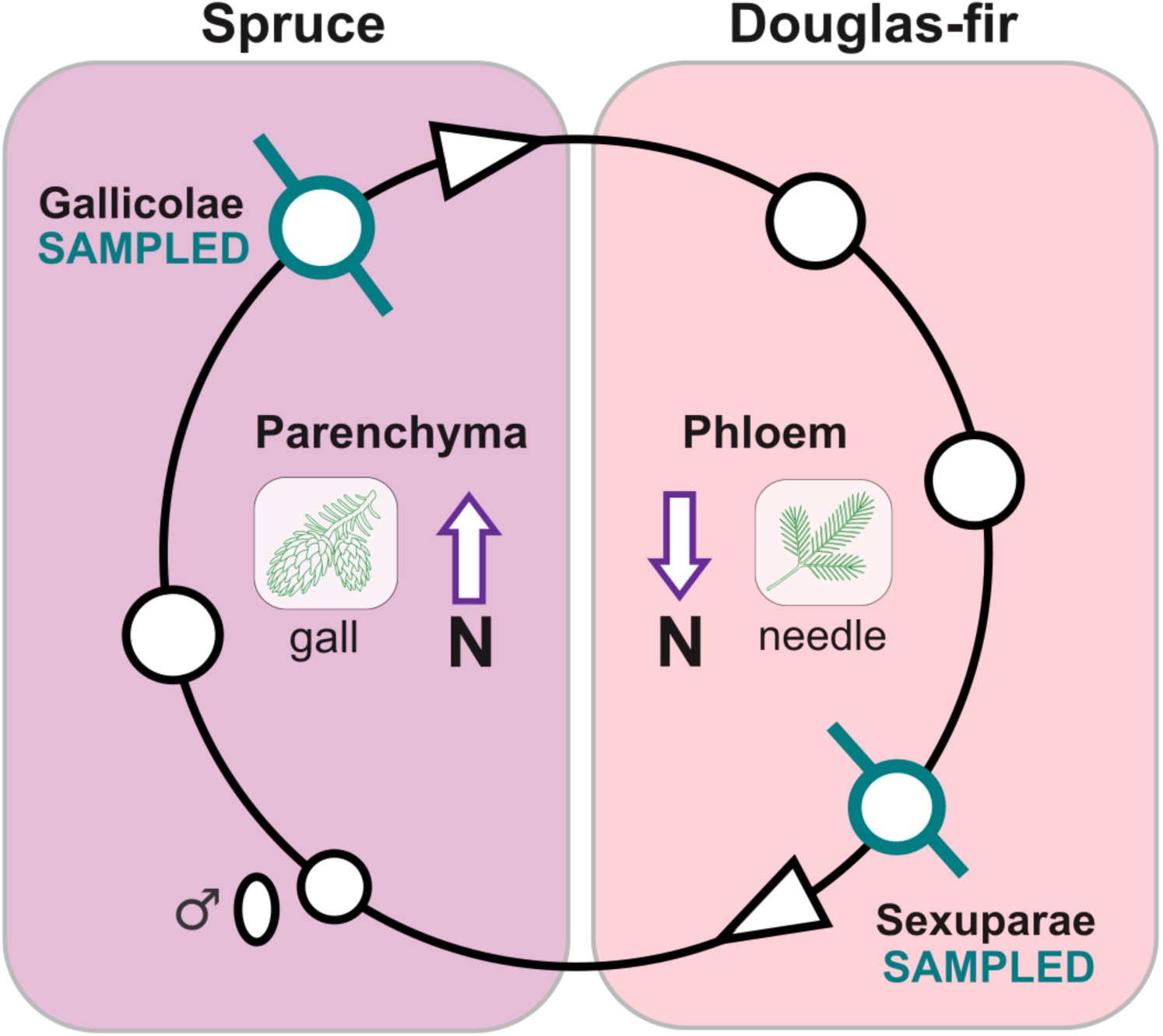
Life cycle and sampled generations of the Cooley spruce gall adelgid (*Adelges cooleyi*). White circles represent successive generations; paired diagonal lines identify winged generations, and arrowheads show the direction of migration between hosts. The gall-feeding gallicolae on spruce and needle-feeding sexuparae on Douglas-fir sampled in this study are outlined and labeled in teal. The small oval beside the male symbol represents the male sexual morph. Purple and coral backgrounds distinguish the spruce and Douglas-fir phases, respectively. Gallicolae feed on gall parenchyma, whereas Douglas-fir generations feed on needle phloem. The opposing N arrows indicate the predicted higher nitrogen availability of gall parenchyma relative to Douglas-fir needles.

The Cooley spruce gall adelgid, *Adelges cooleyi*, is a host-alternating, gall-inducing insect that is native to the Rocky Mountains and Cascade Mountains in western North America, and has been introduced to eastern North America (Ahern et al. 2009). It alternates between spruce (*Picea* spp.; gall-feeding) and Douglas fir (*Pseudotsuga menziesii*; needle-feeding) during its two-year life cycle (Fig. 1) (Annand 1928). Both trees are typically required to complete its life cycle, though some populations have been reported to persist exclusively on spruce (Cumming 1962). The insect maintains dual-obligate symbioses with bacteria that play complementary roles in EAA and vitamin biosynthesis (Dial et al. 2022). “*Ca*. Vallotia cooleyia” (hereafter *Vallotia*), is a betaproteobacterium in the *Mycetohabitans* clade, has a genome of 1.1 Mb, and retains the majority of genes required for EAA and vitamin provisioning. “*Ca*. Gillettellia cooleyia” (hereafter *Gillettellia*), is a gammaproteobacterium within the *Serratia symbiotica* clade, has a slightly larger genome of 1.4 Mb and complements *Vallotia* by providing missing metabolic functions. Both symbionts reside within the same bacteriocytes (von Dohlen et al. 2017), and as is typical of other dual-obligate systems, neither symbiont retains full pathways for all EAAs, and both are missing genes for vitamins and non-essential amino acid (NAA) biosynthesis, necessitating host enzymes for nutrient production and transport.

Here, we investigated how the host-symbiont consortium of *A. cooleyi* responds to natural dietary variation between the comparatively nutrient-rich galls of spruce and nutrient-poor phloem of Douglas-fir needles. We hypothesized that the consortium would display contrasting responses according to feeding environment, in the form of differential expression of symbiont genes involved in nutrient biosynthesis and transport, changes in expression of host genes supporting symbionts (i.e. in bacteriocytes), and adjustment of symbiont and bacteriocyte numbers in bacteriomes. We predicted that needle feeders would invest relatively more in symbiont-mediated nutrient provisioning, whereas gall feeders would capitalize on their more nutrient-rich diet to maximize host growth. To test these predictions, we characterized bacteriome architecture, quantified bacteriocyte abundance and symbiont titer, measured symbiont abundance relative to host body mass, and conducted parallel differential expression analyses of *A. cooleyi*, *Vallotia*, and *Gillettellia*.

## METHODS

### Insect collection and experimental design

3rd instar female *Adelges cooleyi* were collected in the Logan, Utah, area from needle-feeding sexuparae on Douglas-fir in June 2022 and gall-feeding gallicolae on spruce in July 2022 (Fig. 1). These generations were selected to compare the same instar in two winged, migratory generations occupying contrasting feeding environments. Each independent biological replicate was collected from a different host tree (six needle-feeding and seven gall-feeding replicates for RNA-seq). Insects were dissected on the day of collection, and paired bacteriomes were separated from whole-body remainders (WBRs) and preserved for RNA extraction, DNA extraction, or microscopy as appropriate. Additional details of the experimental design and sampling procedures are provided in the Supplementary Methods, with assay-specific sample sizes and associated metadata summarized in Supplementary Table S1.

### Bacteriome cell counts, symbiont abundance and body mass

Representative bacteriome images were obtained from live, wet-mounted samples using differential interference contrast (DIC) and autofluorescence microscopy. For cell counts, formalin-fixed, glycerol-mounted bacteriomes were examined, and large symbiont-bearing bacteriocytes and smaller peripheral cells were counted manually. Transmission electron microscopy (TEM) was performed at the Georgia Electron Microscopy Core Facility with a JEOL JEM-1011 microscope; symbiont profiles were counted within 10 x 10 µm fields in ImageJ. Absolute genome copy numbers were quantified by qPCR using single-copy loci from the host (BCAT), *Vallotia* (bioA), and *Gillettellia* (gyrB) with plasmid standard curves. Symbiont titer was expressed as symbiont genome copies per host genome copy in bacteriome extracts. Mean individual insect mass was estimated for each biological replicate by batch-weighing counted groups of third instar adelgids and dividing the net mass by the number of individuals in each batch. As a complementary whole-organism measure, symbiont genome copies per sampled insect were normalized by the corresponding replicate mean body mass.

### RNA extraction, library preparation, and sequencing

Total RNA was extracted from pooled bacteriomes and WBR, DNase-treated, and used to prepare 26 libraries representing both tissues from the 13 independent host-tree replicates. Ribosomal RNA was depleted with the Zymo-Seq RiboFree Total RNA Library Kit 2.0 using a 90-min depletion selected from pilot tests. Libraries were sequenced by Novogene on an Illumina NovaSeq X Plus platform with 150-bp paired-end reads.

### Read processing and differential expression

Reads were quality-checked with FastQC v0.12.0 (Andrews 2010) and trimmed with Trimmomatic v0.41 (Bolger et al. 2014). Residual rRNA reads were removed by mapping to host nuclear, mitochondrial, and symbiont rDNA reference genes with HISAT2 v2.2.1 (Daehwan Kim et al. 2019). The retained reads were mapped separately to the *A. cooleyi* nuclear genome and the *Vallotia* and *Gillettellia* genomes (Dial et al. 2022, 2023), and gene-level counts were generated with featureCounts (Liao et al. 2014). Host, *Vallotia*, and *Gillettellia* count matrices were normalized and analyzed separately in DESeq2 v1.52.0 (Love et al. 2014). Host contrasts compared bacteriome with WBR within each feeding environment and compared needle- with gall-feeding bacteriomes; symbiont contrasts compared feeding environments in bacteriome samples. DESeq2-adjusted P < 0.05 defined statistical significance, and an additional absolute fold-change threshold of 1.5 was applied to DEG sets unless otherwise indicated. Gene counts were normalized separately for *A. cooleyi*, *Vallotia*, and *Gillettellia* prior to differential expression analysis. Hierarchical clustering and principal component analysis of host gene-expression profiles were performed in iDEP 2.0 using the gene-level read-count matrix from featureCounts (Ge et al. 2018).

### Functional analyses

A custom *A. cooleyi* annotation package was generated with AnnotationForge (Carlson and Pages 2017), and GO and KEGG enrichment analyses were performed with clusterProfiler v3.23 in R (Wu et al. 2021). The longest protein isoform of each gene was annotated with eggNOG-mapper 6.0 (Cantalapiedra et al. 2021; Hernández-Plaza et al. 2023) for COG assignment, and metabolic pathways were reconstructed with KEGG Mapper (Kanehisa and Sato 2020). Candidate host and symbiont genes involved in amino-acid, vitamin, cofactor, and transporter functions were curated from KEGG pathways (Kanehisa et al. 2025), published aphid nutritional-symbiosis studies, and the published *A. cooleyi* and symbiont annotations (Dial et al. 2022, 2023). Symbiont annotations were further supported with eggNOG-mapper and HMMER searches (Eddy 2011).

### Statistical analysis

For bacteriocyte counts, qPCR-derived abundance measures, body mass, and other phenotypic comparisons, the biological replicate was the tree or tree-branch sampling unit, and replicate means were compared between feeding environments with two-sided Welch’s t-tests in R (R Core Team 2024). TEM fields were nested within two insects per feeding environment and were therefore summarized descriptively without inferential statistics. Full protocols and analysis parameters are provided in the Supplementary Methods.

## RESULTS

### The dynamic response of bacteriocyte and symbiont abundance to host-plant diets

The abundance of nutritional endosymbionts can vary via changes in symbiont and bacteriocyte numbers across host development, morph, and diet. To test whether host-plant diet shifts alter cellular investment in the provisioning and harvesting of nutrients, our first step was to focus upon cellular responses, particularly in the numbers of symbionts and symbiont-housing bacteriocytes in 3rd instar adelgids sampled across host trees. We first characterized bacteriome organization and then compared cellular and symbiont abundance between feeding environments.

The bacteriome of *A. cooleyi* is a symmetrically bilobed organ whose lobes are connected by a narrow tissue bridge (Fig. 2A, inset) and contain three cell types distinguishable by light and TEM microscopy (Fig. 2A–C). Within each lobe, light microscopy revealed two readily distinguishable cell populations: large internal cells with prominent nuclei and much smaller peripheral cells (Fig. 2A). The two populations were further distinguished by contrasting autofluorescence, with peripheral cells appearing orange and internal cells green (Fig. 2B). TEM resolved a third host cell type, sheath cells enclosing both cell populations, and confirmed that visible intracellular symbionts were restricted to the larger internal cells (Fig. 2C). We therefore define bacteriocytes operationally as host cells containing visible intracellular symbionts and refer to the smaller cells lacking visible symbionts as peripheral cells. Within bacteriocytes, two bacterial morphotypes differing in electron density were visible: an electron-dense morphotype and, in some cells, an intermixed electron-lucent morphotype (Fig. 2C, D). This observation is consistent with the co-occurrence of *Vallotia* and *Gillettellia* within individual bacteriocytes, as previously documented by FISH and TEM (von Dohlen et al. 2017). Within bacteriocytes, each symbiont was enclosed by a symbiosomal membrane and often surrounded by mitochondria (Supplementary Fig. S1). Small vesicle-like membrane profiles within the perisymbiont space were consistent with membrane remodeling and vesicle-mediated exchange at the host-symbiont interface. Numerous ribosome-like particles were visible in the bacteriocyte and symbiont cytoplasms in bacteriocytes of gall feeders but were less conspicuous in the adjacent sheath cell (Supplementary Fig S1). Peripheral cells, in contrast, had darker-staining cytoplasm than adjacent sheath cells and bacteriocytes and contained abundant mitochondria and lipid droplets (Fig. 2C, E).

**Figure 2.**
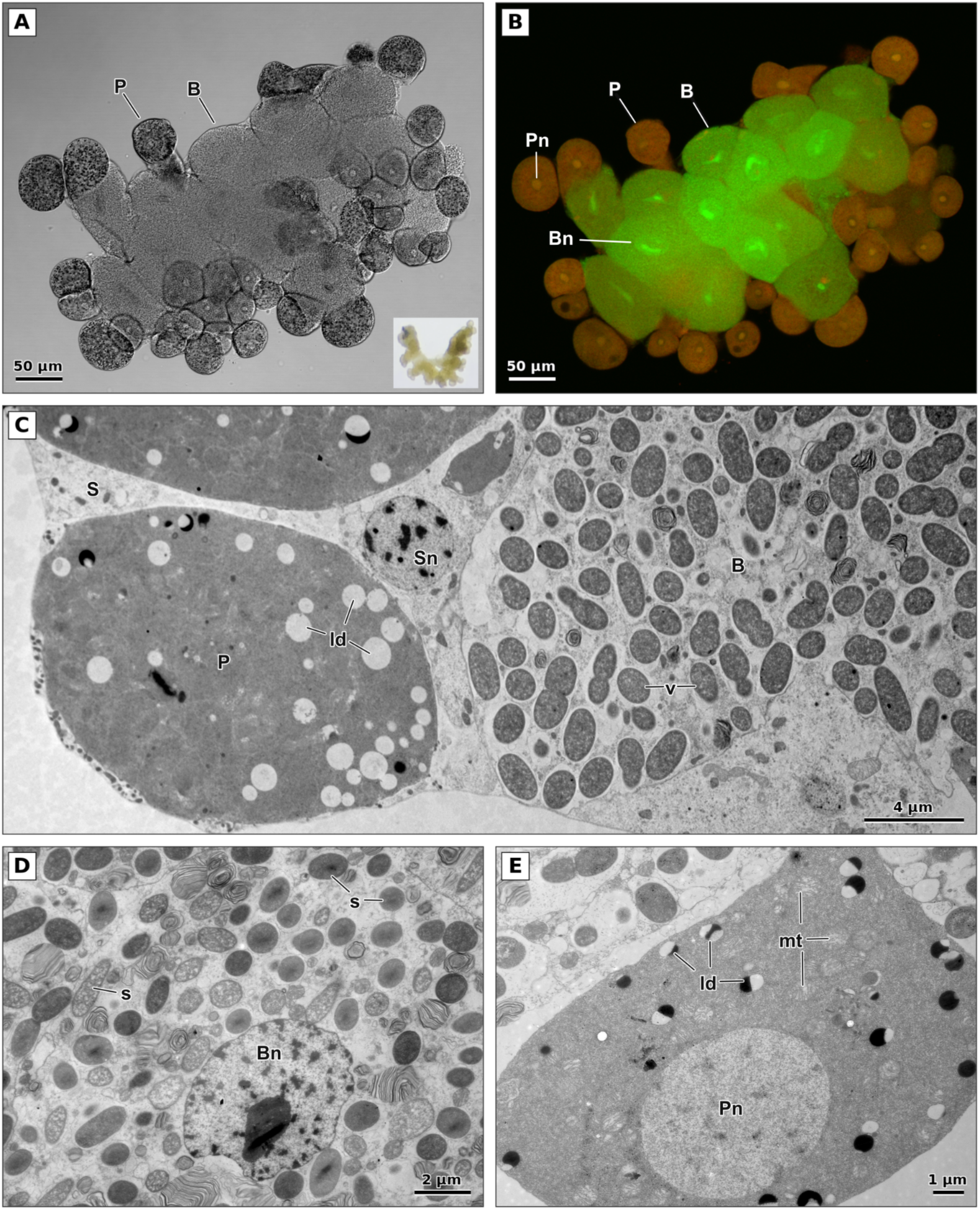
Cellular architecture of the *A. cooleyi* bacteriome. (A) Transmitted-light image of a single bacteriome lobe, showing large internal bacteriocytes surrounded by smaller peripheral cells. (B) Corresponding autofluorescence image of the same lobe. Contrasting endogenous fluorescence distinguishes the internal bacteriocytes (green) from peripheral cells (orange). (C–E) TEM micrographs. (C) Bacteriome margin from a gall-feeding adelgid, showing electron-dense, symbiont-free peripheral cells (left), a symbiont-bearing bacteriocyte (right), and the associated sheath. (D) Bacteriocyte from a needle-feeding adelgid with intermixed electron-dense and electron-lucent bacterial morphotypes consistent with the co-occurrence of *Vallotia* and *Gillettellia.* (E) Peripheral cell from a gall-feeding adelgid. P, peripheral cell; B, bacteriocyte, Pn, peripheral cell nucleus; Bn, bacteriocyte nucleus; S, sheath cell; Sn, sheath cell nucleus; s, symbiont; ld, lipid droplet; mt, mitochondria.

Because differences in host body size could affect how whole-organism symbiont abundance is interpreted, we first compared the mass of 3rd instar adelgids between feeding environments. Gall-feeding adelgids had an average mass of 0.119 ± 0.042 mg (n = 6), approximately 2.38 times that of needle-feeding adelgids (0.050 ± 0.007 mg; n = 7; Welch’s t(5.24) = −4.00, p = 0.009; Fig. 3A). This difference is consistent with previous studies showing that the galling generation lays more eggs than the needle-feeding generation (Chrystal and Story 1922; Cameron 1936; Parry 1978) and with the strong relationship between insect nutrition, body size and fecundity (Honěk 1993; Awmack and Leather 2002). We therefore evaluated diet-associated investment at multiple biological scales, including bacteriome cell numbers, symbiont abundance relative to host genome number in the bacteriome, and symbiont abundance relative to host mass (Fig. 3).

**Figure 3.**
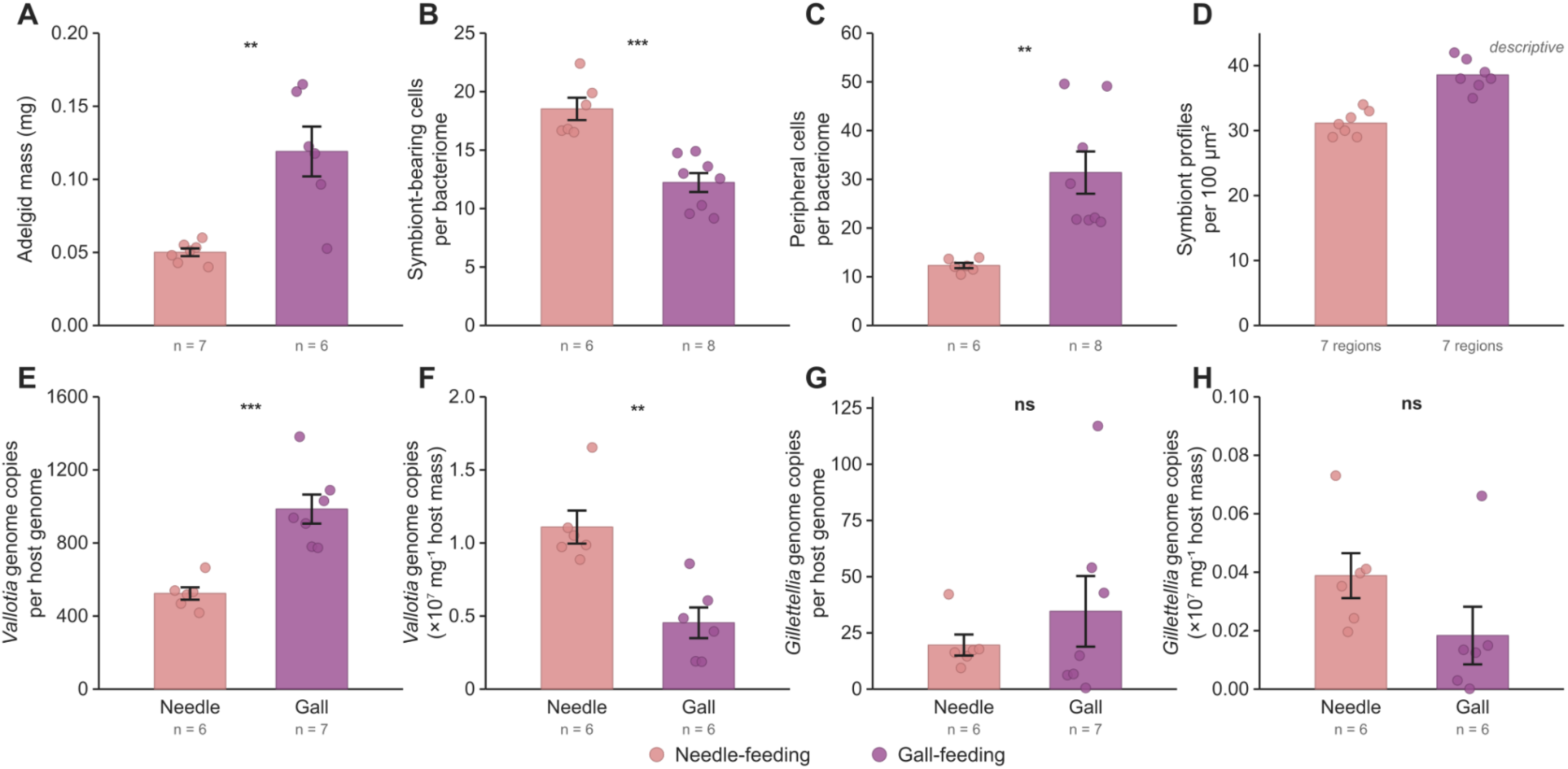
Phenotypic responses of *A. cooleyi* to host-plant environment. For (A–C) and (E–H), bars show means ± SE and points show independent tree-level biological replicates. (A) Individual body mass. (B) Symbiont-bearing bacteriocytes per bacteriome. (C) Peripheral cells per bacteriome. (D) Total symbiont profiles per 100 µm² TEM field; bars and points show the mean and seven fields sampled from two insects per environment, summarized descriptively without inferential testing. (E, G) *Vallotia* and *Gillettellia* genome copies per host genome, respectively. (F, H) Corresponding symbiont genome copies per milligram of host mass, expressed as × 10⁷ copies mg⁻¹. Asterisks indicate two-sided Welch’s t-tests (*p < 0.05; **p < 0.01; ***p < 0.001); ns, not significant.

The cellular composition of the bacteriome differed between gall- and needle-feeding adelgids. For this analysis, we quantified symbiont-bearing bacteriocytes and smaller peripheral cells associated with the bacteriome; sheath cells were not included in these counts because they could not be consistently distinguished from surrounding cells in light micrographs. Although nutritional symbionts are found in the sheath cells of some aphids (Renoz et al. 2022), our TEM observations did not reveal symbionts within the sheath cells of *A. cooleyi* (Fig. 2C). Needle-feeding adelgids contained more symbiont-bearing bacteriocytes per bacteriome than gall-feeding adelgids, with means of 18.5 and 12.2 cells, respectively (Welch’s t(10.76) = 5.04, p < 0.001; Fig. 3B). In contrast, gall-feeding adelgids contained more peripheral cells per bacteriome than needle-feeding adelgids, with means of 31.4 and 12.3 cells, respectively (Welch’s t(7.21) = −4.37, p = 0.003; Fig. 3C).

We next tested whether diet-associated differences extended to the abundance of symbionts housed within bacteriocytes. As an initial measure, symbiont profile density in TEM sections was descriptively higher in gall-feeding than in needle-feeding bacteriomes (Fig. 3D). These counts did not distinguish between the morphologically similar and intermixed *Vallotia* and *Gillettellia*. To distinguish symbiont responses between the two symbionts, we quantified symbiont genome copies both relative to host genome number and relative to host body mass (Fig. 3E-H). Regardless of feeding environment, *Vallotia* was much more abundant than *Gillettellia*, consistent with the higher sequencing coverage observed for *Vallotia* in our previous genomic work (Dial et al. 2022). Consistent with our TEM observations, *Vallotia* titer, defined as the number of *Vallotia* genome copies per host genome copy in bacteriome extracts, was 1.88-fold higher in gall feeders (985.5 ± 210.2) than in needle feeders (523.4 ± 83.0; Welch’s t(8.06) = −5.35, p < 0.001; Fig. 3E), despite the greater number of symbiont-bearing bacteriocytes in needle feeders. When symbiont genome copies were normalized by host body mass, however, the density of *Vallotia* was higher in needle feeders [(1.109 ± 0.277) × 10⁷ genome copies mg⁻¹] than in gall feeders [(0.454 ± 0.257) × 10⁷ genome copies mg⁻¹; Welch’s t(9.95) = 4.25, p = 0.002; Fig. 3F]. *Gillettellia* titer did not differ significantly between feeding environments, with means of 33.3 ± 40.0 in gall feeders and 18.8 ± 11.0 in needle feeders (Welch’s t(7.05) = −0.91, p = 0.390; Fig. 3G). Mass-normalized *Gillettellia* abundance likewise did not differ significantly between needle and gall feeders [(0.0388 ± 0.0188) × 10⁷ versus (0.0183 ± 0.0242) × 10⁷ genome copies mg⁻¹; Welch’s t(9.43) = 1.64, p = 0.134; Fig. 3H]. Phenotypic data is available in Supplementary Table S2.

### RNA-seq and differential expression between adelgid tissue type, feeding environments, and symbionts

We used a probe-free rRNA-depletion method that allowed us to concurrently sequence host and symbiont mRNAs from the same samples (Supplementary Methods). Across 26 samples, we sequenced a total of 4.86 billion reads, with an average of 187 million reads per sample. Hierarchical clustering of *A. cooleyi* expression profiles, based on the host gene count matrix, separated bacteriome samples from WBR samples at the deepest split and then separated gall and needle feeders within each tissue type (Fig. 4A, Supplementary Fig. S2). Mapped-read profiles also differed between bacteriome and WBR samples and showed the greater abundance of *Vallotia* relative to *Gillettellia* (Fig. 4A). Detailed depletion and mapping statistics are presented in the Supplementary Results and Supplementary Table S3.

**Figure 4.**
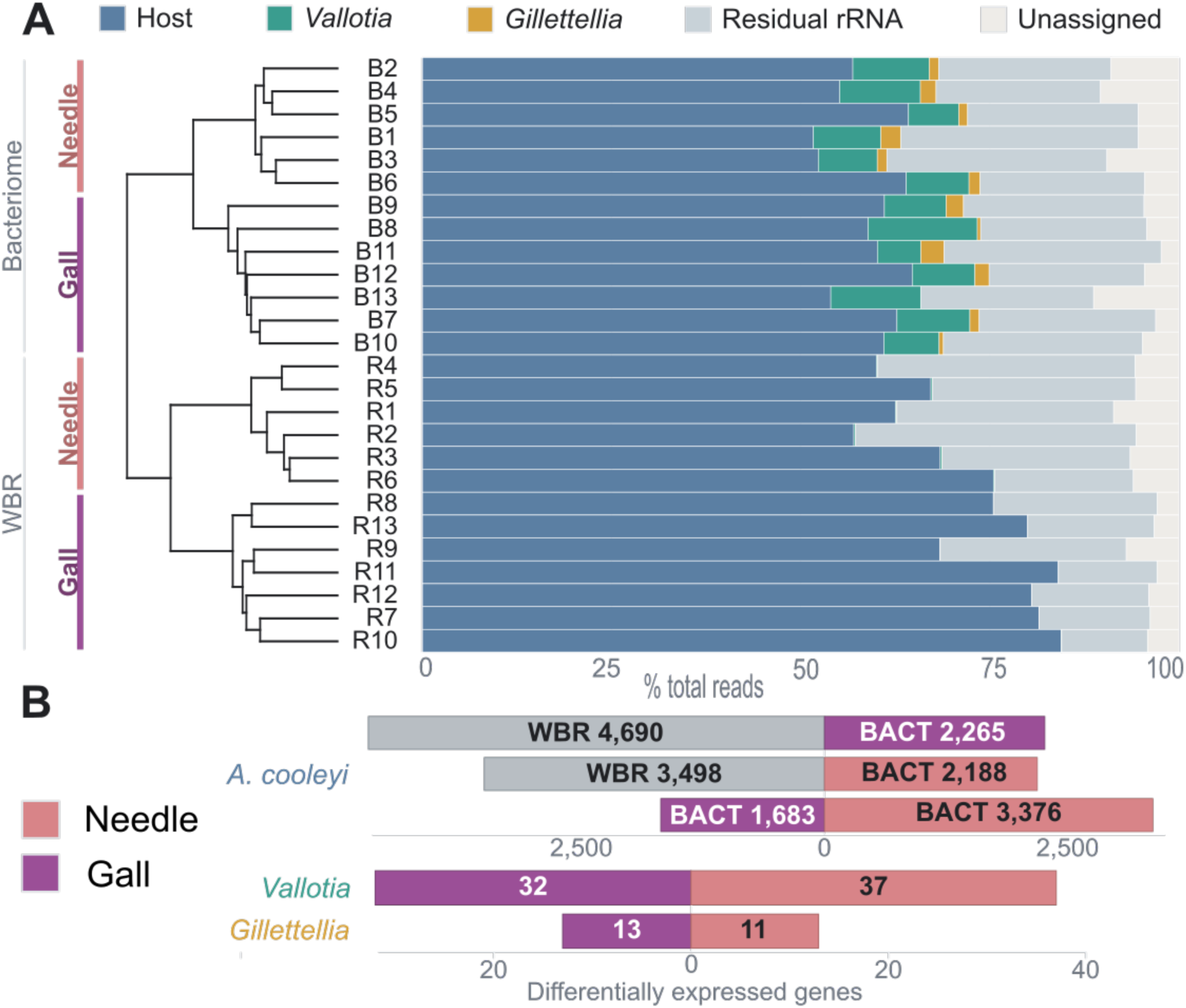
RNA-seq sample composition and differential expression counts. (A) Hierarchical clustering of the 26 bacteriome and whole-body remainder (WBR) samples based on host gene-expression profiles. Stacked bars, ordered according to the host gene-expression clustering, show the percentage of total reads assigned to the host, *Vallotia*, *Gillettellia*, residual nuclear, mitochondrial, or symbiont rRNA, or unassigned. (B) Differential expression of host tissues and symbionts. For the upper two host contrasts, leftward bars show genes upregulated in WBR and rightward bars show genes upregulated in bacteriomes (BACT) within gall and needle feeders, respectively. For the host bacteriome contrast and both symbiont contrasts, leftward bars show genes upregulated in gall feeders and rightward bars show genes upregulated in needle feeders.

Using a 1.5-fold-change cutoff, 5,686 (37.7%) and 6,955 (46.1%) of the 15,100 annotated host genes were differentially expressed between bacteriomes and WBR in needle and gall feeders, respectively (Fig. 4B, Supplementary Fig. S6A, B). We identified 5,059 (33.5%) host genes that were differentially expressed between needle- and gall-feeding bacteriomes (Fig. 4B, Supplementary Fig. S6C). Of the genes upregulated in bacteriomes relative to WBR, 1,360 were shared between feeding environments (Supplementary Fig. S3; Supplementary Results). In the symbionts, 386 *Vallotia* genes and 51 *Gillettellia* genes met the adjusted p-value threshold, of which 69 and 24 also exceeded the 1.5-fold-change threshold, respectively (Fig. 4B). Detailed bacteriome-versus-WBR enrichment results are presented in the Supplementary Results (Supplementary Fig. S3, S4).

### Predicted nutrient-provisioning repertoire of the *A. cooleyi* symbiosis

To define the integrated nutrient provisioning repertoire of the *A. cooleyi* consortium, we curated host and symbiont genes involved in amino acid, vitamin/cofactor metabolism, and metabolite transport from the published *A. cooleyi* genome annotation and our previous symbiont pathway reconstructions, using KEGG pathways and studies of pea aphid nutrition as references (Hansen and Moran 2011; Price et al. 2014; Feng et al. 2019; Smith and Moran 2020; Dial et al. 2022, 2023; Duncan et al. 2023, Fig. 5A–D).

**Figure 5.**
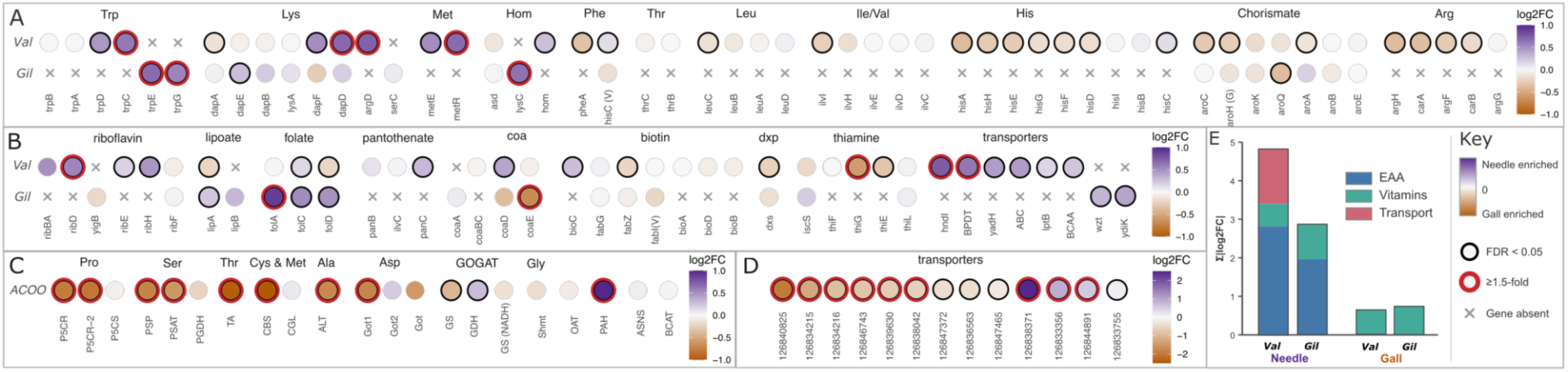
Diet-associated expression of host and symbiont nutrient-related genes. Circle fill encodes log2 fold change (purple, needle-enriched; orange, gall-enriched); black outlines indicate FDR-adjusted p < 0.05, red outlines indicate absolute fold change ≥ 1.5, and x marks a gene absent from a symbiont genome. (A) Symbiont essential amino acid (EAA) and precursor pathways. (B) Symbiont vitamin/cofactor genes and transporters. (C) Host amino acid biosynthesis and interconversion. (D) Host solute and amino acid transporters. Only transporters with <0.05 p-value were included; a full list of identified transporters can be found in Supplementary Table S5. Panels (A–C) share a fill scale; (D) uses a separate scale. (E) Sum of absolute log2 fold changes among symbiont genes related to nutrition that met our FDR and FC cutoffs, partitioned by function and direction of upregulation. *Val*, *Vallotia*; *Gil*, *Gillettellia*; *ACOO*, *A. cooleyi*.

The symbiont set contained 49 *Vallotia* and 19 *Gillettellia* genes associated with EAA biosynthesis and precursor pathways (Fig. 5A). *Vallotia* retained pathways for histidine, leucine, threonine, lysine, and arginine biosynthesis, while host-encoded enzymes were predicted to complete pathways for isoleucine, valine, and methionine (Dial et al. 2022). Both symbionts retained genes for chorismate biosynthesis, while tryptophan biosynthesis was partitioned between *Gillettellia*, which retained *trpEG*, and *Vallotia*, which retained *trpDCAB*. For vitamin and cofactor metabolism, the curated sets contained 28 *Vallotia* genes and 16 *Gillettellia* genes spanning riboflavin, lipoate, folate, pantothenate and CoA, biotin, DXP, and thiamine metabolism (Fig. 5B). We also identified six candidate transporter genes in *Vallotia* and two in *Gillettellia*.

The curated host set contained 21 genes associated with amino-acid metabolism and 13 solute or amino-acid transporters (Fig. 5C, D). These included genes involved in NAA synthesis and interconversion, nitrogen assimilation, and host-complementing reactions involving proline, serine, threonine, cysteine and methionine, alanine, aspartate, glutamate and glutamine, glycine, asparagine, and branched-chain and aromatic amino acids.

To determine whether this predicted repertoire was transcriptionally active, we compared expression of the host genes in bacteriocytes and WBR and examined FPKM values for the corresponding symbiont genes (Supplementary Fig. S5). Most host pathways for NAA biosynthesis were expressed and enriched in bacteriocytes, including those for glutamine, glutamate, proline, threonine, cystathionine, cysteine, ornithine, aspartate, and asparagine (Supplementary Table S4, Supplementary Fig. S5). A suite of amino-acid transporters with orthology to known aphid transporters was also enriched in bacteriocytes (Supplementary Table S5, Supplementary Fig. S5). Both symbionts highly expressed genes required to produce nutrients needed by each bacterium and their host (Supplementary Fig. S5). Notably, *dapD*, which is involved in lysine biosynthesis, was among the most highly expressed genes in *Vallotia*, while *glnA* (glutamine synthetase) and *glnQ* (a glutamine transport ATPase) were highly expressed in *Gillettellia*, suggesting strong investment in nitrogen assimilation and amino acid biosynthesis (Supplementary Tables S6 and S7).

### Diet-associated expression of amino-acid and vitamin pathways

We next tested whether expression of the predicted nutrient-provisioning repertoire differed between feeding environments (Fig. 5). Each EAA biosynthesis gene retained by *Gillettellia* but absent from *Vallotia* (*trpE*, *trpG*, and *lysC*) was upregulated in needle feeders. Together with the high expression of chorismate-biosynthesis genes in both symbionts (Supplementary Fig. S5), this pattern is consistent with *Gillettellia* supplying anthranilate through *trpEG* and contributing to homoserine production through the aspartate-family pathway, while *Vallotia* uses these precursors to produce tryptophan, methionine, threonine, and isoleucine (Fig. 5A). For each pathway in which *Gillettellia* upregulated an EAA biosynthesis gene while needle feeding, *Vallotia* correspondingly upregulated genes in the same pathway, suggesting a concerted response. In addition to tryptophan biosynthesis, *Vallotia* significantly upregulated genes in the lysine and methionine pathways in needle feeders. Several pathways also contained genes that were significantly upregulated in gall feeders, although their fold changes did not exceed our 1.5-fold threshold (Fig. 5A).

Genes associated with vitamin metabolism also differed between feeding environments (Fig. 5B). *Vallotia* significantly upregulated multiple riboflavin-biosynthesis genes (*ribBA*, *ribD*, and *ribH*) in needle feeders, whereas *Gillettellia* contributed complementary riboflavin genes without significant differential expression. *Gillettellia* also upregulated genes involved in lipoate and folate metabolism in needle feeders, including *folA*, a folate biosynthesis function not encoded by *Vallotia*. All annotated symbiont transporter genes were significantly enriched in needle feeders, though only two met our 1.5 fold change cutoff (Fig. 5B, E). Thus, several nutritional functions uniquely contributed by *Gillettellia*, including *trpEG*, *lysC*, and *folA*, were upregulated during needle feeding, alongside increased transporter expression in both symbionts. When aggregated by summing the absolute log₂ fold changes of genes meeting both our FDR and fold-change thresholds, both symbionts showed a stronger overall transcriptional response in nutrient provisioning pathways during needle feeding (Fig. 5E).

In contrast to the needle-biased expression of symbiont nutrient provisioning genes, host nutrient-related genes were predominantly upregulated in gall feeders. Complete host gene-level expression results and functional annotations are provided in Supplementary Data S1. Ten host NAA-biosynthesis genes participating in serine, alanine, proline, arginine, cysteine, glycine, and threonine production were upregulated in gall-feeding bacteriomes (Fig. 5C; Supplementary Table S4). Gall feeders upregulated proton-coupled amino-acid transporter 4-like (NCBI Gene ID: 126834215), proton-coupled amino-acid transporter 2-like (126834216), excitatory amino acid transporter 2 (126838042), amino acid transporter AVT1J (126839630), proton-coupled amino-acid transporter-like protein CG1139 (126840825), and high affinity cationic amino acid transporter 1-like (126846743) (Fig. 5D; Supplementary Table S5). In contrast, sideroflexin-2 (126833356), Y+L amino-acid transporter 2 (126838371), and cationic amino acid transporter 2-like (126844891) were upregulated in needle feeders (Fig. 5D, Supplementary Table S5). Overall fold changes of amino acid biosynthesis and transport genes were much greater in bacteriome vs. whole body remainder comparisons than in bacteriome vs. bacteriome comparisons (Supplementary Fig. S6).

### Parallel transcriptional responses of symbionts to host feeding environment

Beyond the nutrient-provisioning pathways described above, *Vallotia* and *Gillettellia* exhibited notable parallels in their expression profiles despite differences in titer, phylogenetic origin, and genome reduction. Across feeding environments, the expression profiles of both symbionts were dominated by genes involved in transcription and RNA regulation (*cspG*, *cspC*), translation (including ribosomal proteins *rpmA* and *rpsU*), and protein homeostasis (including chaperonins *groS* and *groL*) (Fig. 6A, B; Supplementary Fig. S7; Supplementary Tables S6 and S7). *Vallotia* and *Gillettellia* also responded in parallel to host diet (Fig. 6C). The strongest signal was detected in gall feeders, in which both symbionts upregulated genes involved in translation, ribosomal structure and biogenesis (COG J) and posttranslational modification, protein turnover, and chaperones (COG O). Both symbionts differentially expressed genes involved in nutrient-related functions, including amino-acid transport and metabolism (COG E), coenzyme transport and metabolism (COG H), and inorganic-ion transport and metabolism (COG P). These categories contained genes upregulated in both feeding environments, but the largest fold changes occurred among genes upregulated in needle feeders. *Vallotia* additionally upregulated more genes involved in cell-wall and membrane biogenesis (COG M) in needle feeders. Diet-associated changes in EAA and vitamin biosynthesis within these broader functional categories are described above (Fig. 5). More detailed analyses of symbiont gene expression, including the most highly expressed genes and gene-level breakdowns by COG category and fold-change magnitude, are provided in the Supplementary Results.

**Figure 6.**
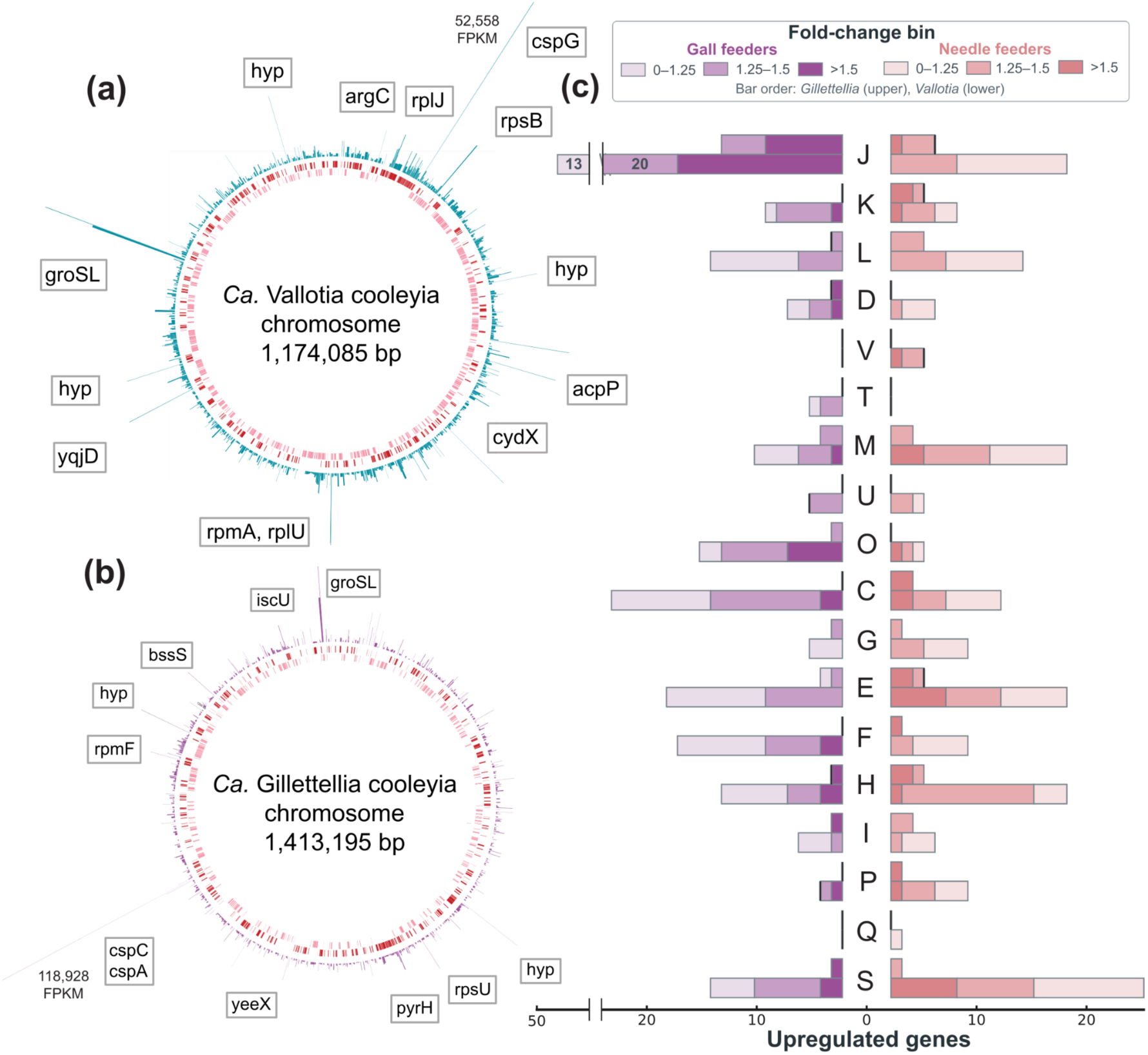
(a–b) Circular genome plots of *Vallotia* and *Gillettellia*. Tracks from outer to inner: (1) histogram showing FPKM values for all genes, with the most highly expressed genes labeled, (2) genes on the forward strand, (3) genes on the reverse strand, (4) differentially expressed genes (orange = upregulated in gall feeders; purple = upregulated in needle feeders). (c) Number of upregulated genes by COG category in gall (left) and needle (right) feeders. For each category, *Gillettellia* (top bar) and *Vallotia* (bottom bar) are shown; shading denotes fold-change bins (0–1.25, 1.25–1.5, >1.5) for genes with adjusted p-values < 0.05. Genes with fold changes >1.5 are considered differentially expressed. COG category abbreviations: J, translation, ribosomal structure and biogenesis; K, transcription; L, replication, recombination and repair; D, cell cycle control, cell division and chromosome partitioning; V, defense mechanisms; T, signal transduction mechanisms; M, cell wall/membrane/envelope biogenesis; U, intracellular trafficking, secretion and vesicular transport; O, posttranslational modification, protein turnover and chaperones; C, energy production and conversion; G, carbohydrate transport and metabolism; E, amino acid transport and metabolism; F, nucleotide transport and metabolism; H, coenzyme transport and metabolism; I, lipid transport and metabolism; P, inorganic ion transport and metabolism; Q, secondary metabolite biosynthesis, transport and catabolism; S, function unknown.

### Contrasting bacteriocyte transcriptional programs across host feeding environments

Functional enrichment analyses revealed broad differences in bacteriocyte gene expression between feeding environments. Among genes upregulated in bacteriocytes of needle feeders, enriched GO terms formed major clusters associated with gene regulation, cell cycle functions, and signaling (Fig. 7A, Supplementary Figure S8). Upregulated genes assigned to these terms included transcription factors, chromatin-remodeling proteins, enzymes involved in DNA replication and repair, cell-cycle regulators, ion transport, and components of the Hedgehog, Notch, MAPK, Wnt, and Hippo signaling pathways (Fig. 7; Supplementary Data S1). RhoA, a component of Wnt signaling that regulates cytoskeletal dynamics and cell-cycle progression, was also upregulated. Upregulated genes also included engrailed, abdominal A, and abdominal B, which have been previously implicated in bacteriocyte development, whereas ultrabithorax, distal-less, and antennapedia were not upregulated (Braendle et al. 2003; Matsuura et al. 2015, Supplementary Data S1).

**Figure 7.**
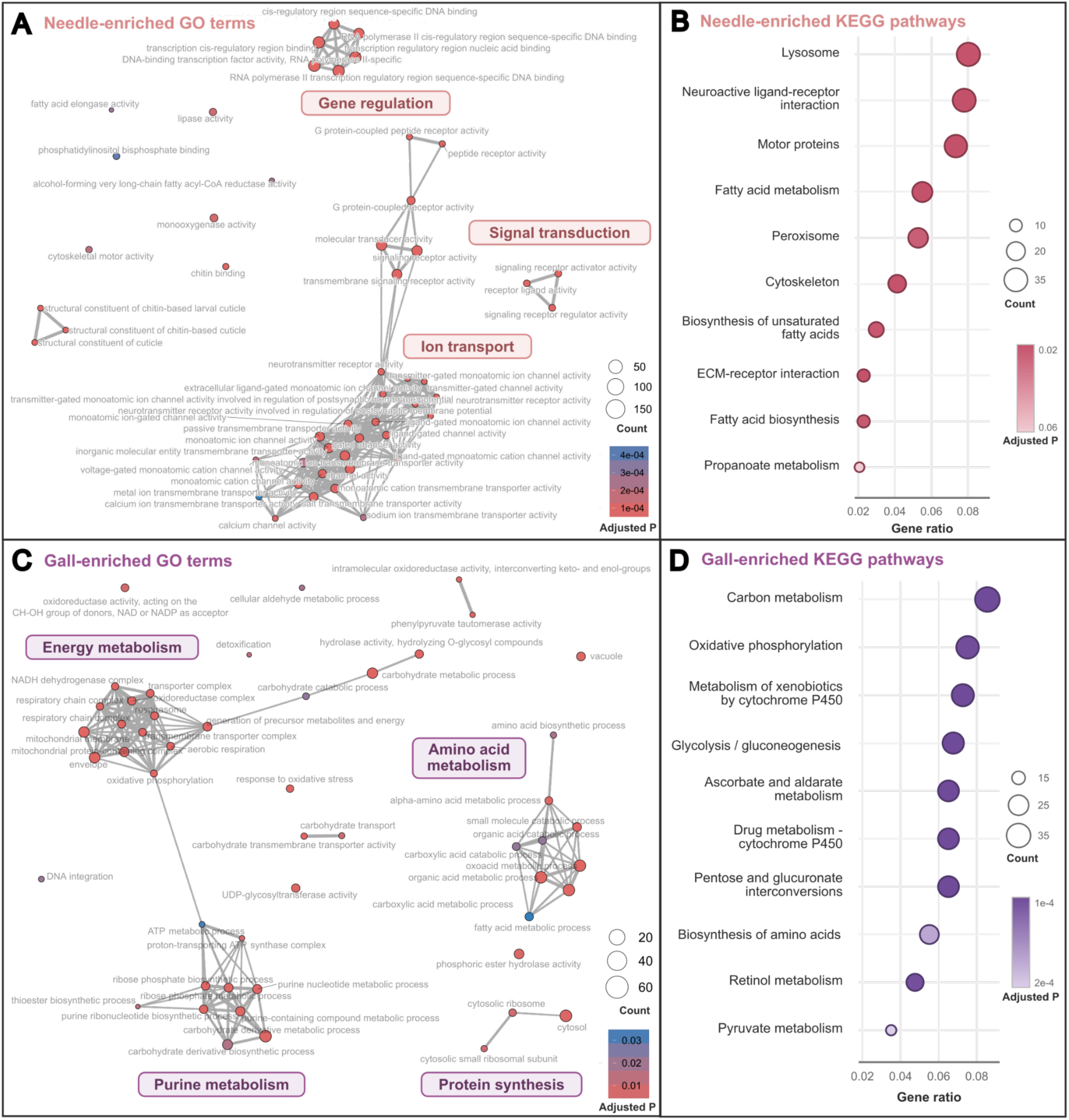
GO term and KEGG enrichment of differentially expressed host genes in bacteriocytes of gall feeders vs. needle feeders. (A) Enrichment map of GO molecular function terms for genes upregulated in needle feeders, highlighting clusters in gene regulation, signal transduction, and ion transport. (B) KEGG pathway enrichment for needle-enriched genes. (C) Enrichment map of GO terms for genes upregulated in gall feeders, with clusters in energy metabolism, amino acid metabolism, purine metabolism and protein synthesis. (D) KEGG pathway enrichment for gall-enriched genes. GeneRatio represents the number of upregulated genes assigned to a given KEGG pathway divided by the total number of upregulated genes mapped to KEGG pathways.

The bacteriocytes of needle feeders invested more strongly into membrane trafficking and lysosomal/autophagic pathways. KEGG pathway analysis revealed enrichment of motor proteins, cytoskeletal components, lysosomes, autophagy, peroxisomes, and fatty-acid metabolism and biosynthesis (Fig. 7B; Supplementary Fig. S8). Upregulated genes included alpha- and beta-tubulin chains, myosins, kinesins, dyneins, and other microtubule-associated proteins. Although lysosomal genes were upregulated in both feeding environments, the lysosome was the most significantly enriched KEGG pathway among genes upregulated in needle feeders (Figure 7B).

The bacteriocytes of gall feeders showed coordinated upregulation of genes associated with mTOR signaling and translation. More broadly, upregulated genes showed GO enrichment for energy metabolism, carbohydrate catabolism, amino-acid metabolism, purine metabolism, and ribosomal functions (Fig. 7C; Supplementary Fig. S8). Among the upregulated mTOR-related components was the amino-acid-sensing ragulator complex protein LAMTOR3-A, which activates the growth-promoting mTORC1 complex. Gall-feeders’ bacteriocytes also upregulated 23 genes encoding host ribosomal proteins (Fig. 7C; Supplementary Fig. S8). Translation-related genes were likewise upregulated in both symbionts, producing a parallel pattern across all three symbiotic partners (Fig. 6C; Fig. 7C).

Gall-feeders’ bacteriocytes also showed broad upregulation of genes related to energy metabolism and biosynthesis. These included genes involved in carbohydrate transport, the TCA cycle, oxidative phosphorylation, and purine biosynthesis, as well as numerous genes encoding cytochrome P450s and other detoxification-related enzymes (Fig. 7C, D). Enriched KEGG pathways similarly included carbon metabolism, oxidative phosphorylation, glycolysis/gluconeogenesis, amino-acid biosynthesis, and cytochrome P450-associated xenobiotic metabolism (Fig. 7D).

## DISCUSSION

Over the course of its complex life cycle, the *A. cooleyi* symbiotic consortium transitions through distinct physiological states, often in parallel, as it alternates between host plants and feeding modes. Gall feeders are larger and maintain higher absolute *Vallotia* titer, whereas needle feeders contain more bacteriocytes, maintain more *Vallotia* relative to host body mass, and show greater symbiont investment in nutrient biosynthesis. These observations distinguish a gall-associated state characterized by greater host and symbiont growth from a needle-associated state characterized by greater relative investment in symbiont-mediated nutrient provisioning (Figure 8). Thus, *A. cooleyi* alters both the scale and function of its symbiosis as it moves between spruce galls and Douglas-fir needles.

**Figure 8.**
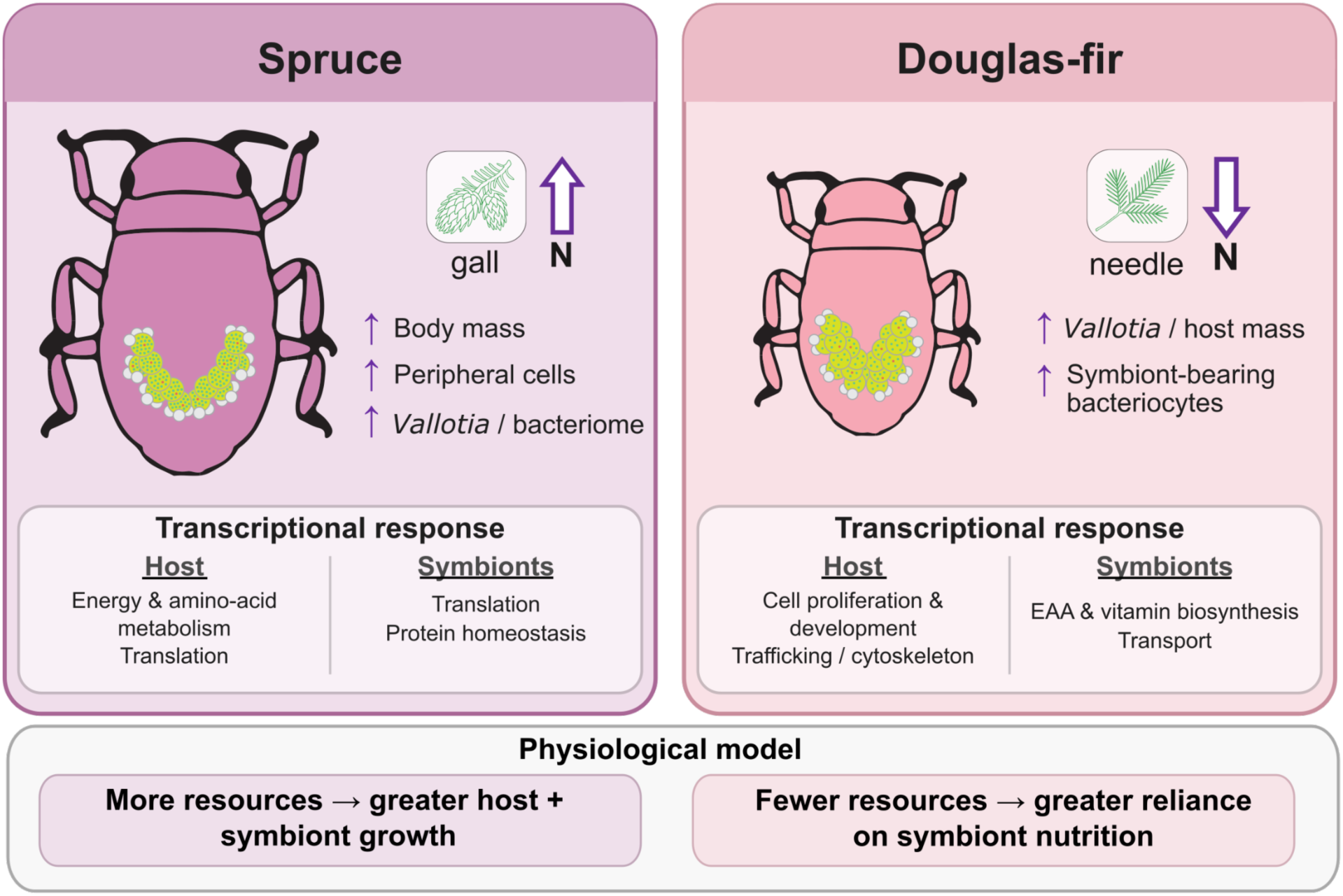
Conceptual model of diet-associated responses in the *A. cooleyi* symbiosis. Gall feeding is proposed to provide more resources for host and symbiont growth, whereas needle feeding increases reliance on symbiont nutrition. Arrows mark traits elevated in each environment; boxes summarize host and symbiont transcriptional responses. N, predicted relative nitrogen availability.

Gall feeding may favor symbiont proliferation by increasing the metabolic resources available within the bacteriome. Pea aphid genotypes with high *Buchnera* titer similarly show elevated mitochondrial energy metabolism in bacteriocytes, and *Buchnera* itself is more metabolically active in this state (Smith and Moran 2020). Colonization by *Serratia symbiotica* also increases ribosome biogenesis and oxidative phosphorylation in pea aphid bacteriocytes (Chen et al. 2026), while carbohydrate availability directly promotes proliferation of *Sodalis pierantonius* in weevils (Dell’Aglio et al. 2023). These studies suggest that greater symbiont growth can be associated with increased energetic and anabolic activity in bacteriocytes, while host nutrient availability can in turn promote or constrain symbiont proliferation (Wilkinson et al. 2007; Zhang et al. 2016; Ribeiro Lopes et al. 2022). mTORC1 integrates nutrient availability with protein synthesis and growth and has been proposed to mediate host-symbiont integration in aphids and mealybugs (James et al. 2018; Bai et al. 2024). In *A. cooleyi*, the upregulation of host mTOR-associated genes and host-symbiont translation machinery in gall feeders, together with higher *Vallotia* titer, raises the possibility that nutrient-sensitive growth signaling helps sustain a larger symbiont population. The peripheral cells surrounding *A. cooleyi* bacteriocytes may contribute to this relationship. They lack visible symbionts, contain abundant mitochondria and lipid droplets, and are much more numerous during gall feeding. Their morphology suggests a role in energy metabolism or storage and mobilization of energy-rich metabolites, which is consistent with the upregulation of genes involved in energy metabolism in gall feeder bacteriomes vs. those of needle feeders due to bulk bacteriome transcriptomics. It is worth noting that *Vallotia* has lost all components of cytochrome oxidase, and *Gillettellia* has lost most genes involved in the TCA cycle (Dial et al. 2022). The simultaneous increase in peripheral cells and *Vallotia* titer therefore raises the possibility that gall feeding expands a host metabolic compartment that helps sustain a larger symbiont population. Cell-specific transcriptomics, lipidomics, isotope tracing, or spatial metabolomics could test whether metabolites move from peripheral cells into neighboring bacteriocytes (Dial et al. 2026; Pereira et al. 2026).

Needle feeders appear to respond to their nutrient-poor diet by expanding the population of bacteriocytes and altering the cellular processes that maintain the symbiosis. This contrasts with the positive relationship between host body mass and bacteriocyte number observed among pea aphid clones (Wilkinson and Douglas 1998), suggesting that bacteriocyte abundance in *A. cooleyi* is not simply determined by host size. More bacteriocytes could increase the total host cellular interface available for maintaining symbionts and exchanging metabolites. Nutritional regulation of bacteriocyte number occurs in aphids, where depletion of individual amino acids can stimulate bacteriocyte proliferation, while severe starvation instead causes bacteriocyte loss and symbiont degradation (Colella et al. 2018; Ribeiro Lopes et al. 2022). Responses to natural host plants are also context dependent: *Bactericera cockerelli* develops more bacteriocytes on its nutritionally superior host without changing *Carsonella* density within bacteriocytes (Reddy et al. 2026). In *A. cooleyi*, developmental and cell-cycle signaling may contribute to the production of additional bacteriocytes, while changes in cytoskeletal, membrane trafficking, lysosomal, and autophagic functions suggest extensive remodeling within those cells. Membrane trafficking and cytoskeletal organization could affect symbiosome maintenance, symbiont positioning, and metabolite exchange, as proposed for high titer bacteriocytes in pea aphids (Smith and Moran 2020). Increased lysosomal activity could instead increase symbiont turnover or recycle bacterial biomass, processes documented during starvation and bacteriocyte senescence in aphids (Simonet et al. 2018; McCutcheon 2021). These cellular responses provide several possibilities for needle feeders to increase nutritional returns from the symbiosis while supporting a smaller total *Vallotia* population.

Despite extensive genome reduction, *Vallotia* and *Gillettellia* also altered their resource allocation in concert as the host feeding environment changed. Translation, ribosomal structure, and biogenesis (COG J) was by far the strongest diet-responsive functional category in both symbionts, while gall-feeder bacteriomes also increased expression of genes involved in ribosome biogenesis and protein synthesis. During needle feeding, both symbionts shifted toward nutrient biosynthesis and transport. Similar resource allocation shifts are well characterized in free-living bacteria. During nutrient limitation, the stringent response increases the abundance of the alarmone (p)ppGpp, which dampens investment in ribosome production and translation while redirecting resources toward biosynthetic and stress-related functions. Under nutrient-rich conditions, lower (p)ppGpp permits greater expression of translational machinery (Dai and Zhu 2020). In bacteria, this response is controlled principally by the (p)ppGpp synthetases RelA and SpoT. Similar regulatory flexibility can persist even after extensive genome reduction. Reed beetle symbionts with genomes of approximately 0.5 Mb alter translation and amino acid biosynthesis in response to temperature and host life stage despite retaining only a small repertoire of transcriptional regulators (Carvalho et al. 2025). Carvalho et al. proposed transcription attenuation and, potentially, ppGpp acting through retained DksA or RNA polymerase as mechanisms underlying these responses. Indeed, *Vallotia* and *Gillettellia* each retain DksA, which is significantly differentially expressed in *Vallotia* of gall feeders but with a marginal fold change.

However, the canonical machinery for the stringent response has been degraded in *Vallotia* (1.1 Mb) and *Gillettellia* (1.4 Mb): neither bacterium retains *relA*; *Gillettellia* has also lost *spoT*, and *Vallotia* retains *spoT* with only modest diet-associated expression differences. The loss of this machinery leaves the parallel response of the two symbionts mechanistically unexplained. Reduced symbionts can retain regulatory activity through small RNAs, transcription attenuation, and other residual mechanisms (Hansen and Degnan 2014; Bennett and Chong 2017; Thairu et al. 2018; Thairu and Hansen 2019; Carvalho et al. 2025; Gilliland et al. 2026). The bacteriocyte environment could provide a common regulatory input to *Vallotia* and *Gillettellia* without dedicated transcription factors; for example, amino-acid availability can be sensed through charged-tRNA abundance and ribosome-mediated transcription attenuation (Carvalho et al. 2025). Smith and Moran (2020) found that the same *Buchnera* haplotype changes gene expression among different host genotypes, showing that the bacteriocyte environment can influence transcription in a highly reduced symbiont, although the sensing mechanisms remain unresolved. Changes in host-derived amino acids, carbon substrates, cofactors, or other metabolites could therefore provide a common environmental signal to *Vallotia* and *Gillettellia*, while the molecular mechanisms by which each symbiont senses and responds to those signals remain unknown.

Fluctuating host dependence on symbiont nutritional functions may contribute to the repeated replacement of obligate symbionts across adelgid evolution (Toenshoff et al. 2014; von Dohlen et al. 2017; Dial et al. 2022). This possibility is particularly relevant for *Gillettellia*, which contributes relatively few nutritional functions not also encoded by *Vallotia*, several of which are more highly expressed during needle feeding. Among these, *trpEG* is especially consequential because loss of this upstream contribution would interrupt tryptophan provisioning by the entire consortium. If reliance on this function is reduced during prolonged feeding on nutritionally favorable spruce tissue, selection maintaining it may weaken relative to periods when the host depends more strongly on nutrient provisioning by its symbionts. Across adelgids, tryptophan biosynthesis has been repeatedly partitioned between symbionts, with *trpEG* retained in one partner and *trpDCAB* in another, and losses of these genes appear to have accompanied symbiont replacement (Dial et al. 2022). Similar partitioning of tryptophan biosynthesis between obligate symbionts occurs in aphids, psyllids, and mealybugs (Gosalbes et al. 2008; McCutcheon and von Dohlen 2011; Sloan and Moran 2012; Manzano-Marín et al. 2016). *Gillettellia* also persists at much lower abundance than *Vallotia* across both feeding environments; a smaller within-host population may contribute to a smaller effective population size and increase the influence of drift on its few unique functions. However, the low-abundance *Profftia* and its *Vallotia* partner in larch adelgids appear to have accumulated genomic change at broadly similar rates over the period examined by Dial et al. (2022), suggesting that symbiont abundance alone may not predict rates of genome evolution. Transmission bottlenecks, mutation rate, and the strength of selection on individual functions are therefore likely to further shape genome evolution (Choi et al. 2025). To assess the potential role of diet-dependent selection, comparisons between host-alternating adelgids and lineages restricted to one phase of the life cycle can test whether functions preferentially deployed in one nutritional environment show corresponding changes in evolutionary constraint.

In summary, host alternation repeatedly shifts the *A. cooleyi* symbiosis between a gall-associated state that supports growth of the host and symbionts and a needle-associated state with greater relative investment in bacterial nutrient provisioning. The mitochondria- and lipid-rich peripheral cells may provide metabolic support to the bacteriome during symbiont growth, while the parallel response of *Vallotia* and *Gillettellia* shows that transcriptional responsiveness persists despite extensive loss of bacterial regulatory machinery. Thus, the nutritional relationship among *A. cooleyi*, *Vallotia*, and *Gillettellia* is dynamic across the host life cycle, with each feeding environment changing both the resources available to the symbiosis and the functions demanded from it. These findings also provide a physiological context for the hypothesis that fluctuating selection for nutritional provisioning across complex adelgid life cycles promotes recurrent symbiont replacement.

## Supporting information

Supplementary Tables S1 through S7

Supplementary Methods and Results

## ACKNOWLEDGMENTS

We gratefully acknowledge the support and resources provided by Georgia Electron Microscopy, the Georgia Genomics and Bioinformatics Core, and the Georgia Advanced Computing Resource Center at the University of Georgia, as well as the Microscopy Core Facility and the Center for Integrated BioSystems Genomics Core Laboratory at Utah State University. We especially thank Mary Ard for her assistance with electron microscopy.

## DATA AVAILABILITY

Raw RNA-seq reads will be deposited in the NCBI Sequence Read Archive (SRA), and accession numbers will be provided in a subsequent version of this manuscript. Additional data supporting the findings of this study are provided in the supplementary materials.

## AUTHOR CONTRIBUTIONS

C.D.v.D. and G.R.B. conceived the project. G.R.B., C.D.v.D. and D.T.D. designed the study, and D.T.D. led the development and refinement of the experimental methodology with input from G.R.B. D.T.D. and C.D.v.D. led fieldwork, with contributions from A.O.A., T.A.P., and G.R.B. C.D.v.D. identified collection sites, provided specimens, and made laboratory facilities available. D.T.D. led laboratory experiments with contributions from A.O.A., T.A.P., C.D.v.D., G.R.B., and C.M.S. D.T.D. analyzed the data, developed the conceptual framework for interpreting the results, prepared the figures, and wrote and revised the manuscript. C.D.v.D., G.R.B., C.M.S., and N.P.H. contributed to the interpretation of results and intellectual development and framing of the manuscript. G.R.B. supervised the research and provided laboratory facilities. C.D.v.D., G.R.B., and D.T.D. acquired funding. All authors reviewed the manuscript.

