## Supplementary Methods and Results for "Coordinated responses of bacteriocytes and their symbionts to natural dietary shifts across an insect life cycle"

**Insect sampling and developmental stage selection.** *A. cooleyi* was collected from Douglas-fir (*Pseudotsuga menziesii*) and spruce (*Picea* sp.) in Logan Canyon, Utah and near Utah State University campus, in June and July 2022, respectively (Supplementary Table S1). Before sampling, we examined individuals from eggs through all four instars and the adult stage. Across generations, the appearance of large wing buds was associated with partial, loosely integrated bacteriomes. Because bacteriocyte and symbiont populations can change across nymphal growth and decline near the reproductive stage (Simonet et al. 2018; Pers and Hansen 2021), we standardized sampling at the third instar. We sampled needle-feeding sexuparae on Douglas-fir and gall-feeding gallicolae on spruce. Both develop into winged migrants, providing comparable life stages in the two feeding environments (Ahern et al. 2009, Fig. 1).

To reduce confounding effects of adelgid genotype on host or symbiont expression, symbiont titer, and bacteriocyte number (Vogel and Moran 2011; Smith and Moran 2020), each independent biological replicate was collected from a different host tree, for a total of 13 trees. Previous population-genetic analyses of *A. cooleyi* found evidence of gene flow among populations in the central Rocky Mountains, including Utah (Ahern et al. 2009), supporting the comparison of gall- and needle-feeding morphs sampled in this region. Six needle-feeding and seven gall-feeding biological replicates corresponding to 13 different trees were used for RNA-seq. Phenotypic assays used available replicate samples, with assay-specific sample sizes reported in Supplementary Table S1. The same individuals were used when possible, otherwise individuals from the same branch or gall were used. Infested branches were cut at the stem base and returned immediately to the laboratory for same-day processing.

**Adelgid dissection and tissue preservation.** Insects were gently removed from branches or galls, placed in 30 µl ice cold PBS containing 1% BSA in a Petri dish, and rapidly dissected under a stereomicroscope with fine forceps and dissecting needles. Bacteriomes were separated from the remaining host tissues. For RNA-seq, 30 bacteriome pairs per replicate were transferred in 3-5 µl buffer into DNA/RNA Shield (Zymo Research), homogenized with a rotor-stator homogenizer, and frozen at -80°C. Matched WBRs were held in cold PBS with 1% BSA, pelleted at 500 x g for 5 min, cleared of supernatant, and frozen at -80°C.

For qPCR, bacteriome pairs and corresponding WBRs from 20 insects per replicate were collected in PBS containing 2% sarcosyl and 250 µg proteinase K and stored at -80°C until DNA extraction. For cell counts, bacteriome pairs were fixed for 20 min in 3.7% formalin containing 1% BSA in PBS and mounted in 50% glycerol containing 1% BSA in PBS. For TEM, explanted bacteriomes were fixed in 3% glutaraldehyde in sodium phosphate buffer.

**Individual mass estimation.** For each biological replicate, insects were collected from one tree and, when possible, the same branch. A vessel was weighed empty and again after addition of a counted batch of third-instar adelgids. Net mass was divided by the number of insects counted in each batch to obtain the replicate mean mass per individual. Replicate means, rather than individual insects within a batch, were treated as independent observations.

**Bacteriocyte and symbiont imaging.** The bacteriome was approximately one to three cells thick, and slide mounting compressed the organ sufficiently to visualize its cells. For representative imaging, live bacteriomes were wet-mounted and examined by differential interference contrast (DIC) and autofluorescence microscopy at 20× magnification using a Leica DMR upright compound microscope with Nomarski optics. Fluorescence was visualized using filter cubes corresponding to green (488 nm) and red (543 nm) channels. Large symbiont-bearing bacteriocytes and small peripheral cells were distinguished by size, position, and autofluorescence, and all visible cells of each type were counted manually in fixed, slide-mounted bacteriome pairs. Sheath cells were excluded because they could not be distinguished consistently in light micrographs. Representative confocal images (Fig. 2A,B) were obtained using a Zeiss LSM 880 confocal microscope with comparable laser wavelengths.

Glutaraldehyde-fixed samples were processed by the Georgia Electron Microscopy Core Facility. Samples were rinsed three times for 10 minutes each in 0.1 M Sorenson’s phosphate buffer, post-fixed in 1% osmium tetroxide for 1 hour, and rinsed again three times for 15 minutes each in the same buffer. Following two rinses in deionized (DI) water, samples were dehydrated through an ethanol series of 30%, 50%, 75%, two changes of 95%, and two changes of 100% ethanol (15 minutes per step), followed by two 10-minute washes in 99.5% acetone. Samples were then treated twice with propylene oxide for 15 minutes each and infiltrated with epoxy resin (Epon:Araldite:DDSA:DMP-30, 1:1:2.044:0.0932 by weight) using successive propylene oxide:epoxy mixtures of 2:1, 1:1, and 1:2 (2 hours each), followed by two 2-hour washes in pure epoxy resin. Samples were embedded in epoxy resin and polymerized overnight at 65°C. Sections were mounted on 200-mesh hexagonal copper grids (Electron Microscopy Sciences), stained with 2% uranyl acetate for 30 minutes, rinsed in DI water, stained with Reynolds’ lead citrate for 8 minutes, rinsed again in DI water, and air-dried on filter paper. Sections were examined using a JEOL JEM-1011 transmission electron microscope. Symbiont profiles were counted in 10 × 10 µm fields using the ImageJ Cell Counter plugin. The two symbionts were not distinguished in these counts because their profiles were morphologically similar and intermixed. Seven fields per feeding environment were sampled across two insects per environment; because fields were nested within individuals, these observations were used descriptively and were not subjected to inferential statistics.

**DNA extraction and qPCR.** Samples were thawed and incubated at 62°C for 1 h, followed by addition of 25 µg RNase A and incubation for 2 min. DNA was isolated by phenol:chloroform extraction and ethanol precipitation in 0.3 M sodium acetate (pH 5.2), resuspended in nuclease-free water, and assessed with a NanoDrop spectrophotometer (Thermo Scientific). qPCR assays targeted single-copy genes from the host and each symbiont, designed in Primer3 (Rozen and Skaletsky 1999) from the published genomes (Dial et al. 2022a, 2023). The targets and primers were *A. cooleyi BCAT* (forward, 5'-CAA ACT GAG TGG TGC GGA AA-3'; reverse, 5'-CTT ACA GAT CGG TTC GGG GA-3'), *Vallotia bioA* (forward, 5'-TGT GCT AGT GGG TTC GTG AT-3'; reverse, 5'-ATA GCC ACC ACT GAT GCC TT-3'), and *Gillettellia gyrB* (forward, 5'-AGC ACC GTT ATC CAC CTG AA-3'; reverse, 5'-AGA CGG CTC AAA TAC CTG GT-3').

For absolute calibration, PCR products were cloned and amplified in *Escherichia coli* with the StrataClone PCR Cloning Kit, plasmids were purified with the GeneJET Plasmid Miniprep Kit, and concentrations were determined by NanoDrop. Copy numbers were calculated from plasmid concentration and molecular weight. Six-point 10-fold standard curves ranged from 10^7 to 10^2 copies. Each biological sample was run in four technical reactions on a Qiagen Rotor-Gene Q system with QuantiNova SYBR Green PCR Master Mix. Cycling conditions were 95°C for 5 min; 54 cycles of 95°C for 5 s and 60°C for 20 s; and a melt curve from 60°C to 90°C in 1°C increments. Copy-number estimates were corrected for assay dilution and retained as pooled-extraction totals. Because each bacteriome and matched WBR extraction contained 20 insects, per-insect values were obtained by dividing each pooled copy number by 20. Whole-organism abundance was calculated as the sum of paired bacteriome and WBR values per insect divided by replicate mean individual mass (mg), yielding genome copies per mg. Bacteriome titer was calculated as the ratio of symbiont to host BCAT copies from the same bacteriome extract. For paired cell-count data, copies per large bacteriocyte were estimated as pooled bacteriome symbiont copies divided by 20 and by the replicate mean large-cell count; this is an indirect replicate-level estimate. One needle-feeder replicate (AcN3i_5) was excluded because of anomalously low bacteriome copy recovery across BCAT, bioA, and gyrB (Supplementary Table S2). Biological-replicate means were compared between feeding modes using two-sided Welch's t-tests in R (R Core Team 2024).

**Phenotypic statistical analyses.** Analyses were performed in R. For body mass, bacteriocyte counts, qPCR-derived titer, and mass-normalized symbiont abundance, the independent unit was the tree or tree-branch replicate. Replicate means were compared between feeding environments with two-sided Welch's t-tests. Statistical results and final sample sizes are reported in the Results and figure legends. TEM profile counts were summarized descriptively as noted above.

**RNA extraction, library preparation, and sequencing.** RNA was extracted from each bacteriome and WBR sample with the Zymo Quick-RNA Tissue/Insect Microprep Kit and treated with the Invitrogen TURBO DNA-free Kit. Ribosomal RNA was depleted and sequencing libraries were prepared from 100 ng RNA with the Zymo-Seq RiboFree Total RNA Library Kit 2.0 using 14 PCR cycles. Pilot libraries were depleted for 60, 90, or 120 minutes. Ninety minutes was selected because it removed more rRNA than 60 min, whereas 120 min produced little additional reduction. Comparisons of FPKM values did not indicate a substantial systematic change in transcript abundance across depletion durations. Library concentrations were measured with the Qubit dsDNA Broad Range Assay Kit (Thermo Fisher Scientific), and insert-size distributions were assessed with an Agilent Fragment Analyzer. Libraries were sequenced by Novogene on an Illumina NovaSeq X Plus platform with 150-bp paired-end reads.

**RNA-seq read processing and mapping.** Raw-read quality was assessed with FastQC v0.12.0 (Andrews 2010). Trimmomatic v0.41 (Bolger et al. 2014) was used for adapter and quality trimming with the following settings: ILLUMINACLIP:TruSeq3-PE.fa:2:30:10, LEADING:3, TRAILING:3, SLIDINGWINDOW:4:20, and MINLEN:36. To remove residual rRNA reads after depletion, trimmed reads were mapped with HISAT2 v2.2.1 (Kim et al. 2019) to host nuclear and mitochondrial rRNAs and symbiont rRNAs. Unmapped read pairs were extracted with SAMtools v1.24 (Li et al. 2009), and paired FASTQ files were recovered with the bamtofastq function in BEDTools v2.30.0 (Quinlan and Hall 2010).

The retained non-rRNA reads were mapped separately with HISAT2 to the *A. cooleyi* nuclear genome (RefSeq GCF_023614345.1) and to the *Vallotia* (GCA_020541305.1) and *Gillettellia* (GCA_020541285.1) genomes (Dial et al. 2022, 2023). For host mapping, splice sites and exon coordinates were extracted from the NCBI GTF annotation with the HISAT2 extract_splice_sites.py and extract_exons.py scripts and supplied during index construction and mapping. Alignment files were checked with SAMtools to confirm the absence of reads in annotated rRNA regions.

**Gene-level quantification and differential expression.** Reads assigned to each gene were quantified from the host and symbiont alignment files with featureCounts (Liao et al. 2014). Host, *Vallotia*, and *Gillettellia* count matrices were supplied separately to DESeq2 v1.52.0 (Love et al. 2014) for size factor normalization and differential expression testing. Host contrasts compared bacteriome with WBR within needle feeders, bacteriome with WBR within gall feeders, and needle- with gall-feeding bacteriomes. Each symbiont was analyzed independently for the contrast between needle- and gall-feeding bacteriomes. Analyzing each organism separately prevents the much larger and more variable host count matrix from influencing symbiont normalization.

Genes with a DESeq2-adjusted P value $< 0.05$ were treated as statistically significant. DEG sets used for summary counts and downstream enrichment additionally required an absolute fold change >= 1.5 for the host and both symbionts. Genes meeting the adjusted-P threshold but not the fold change threshold were retained where figures explicitly distinguish statistical significance from fold change.

**Host enrichment and functional annotation.** An organism annotation package for *A. cooleyi* was generated with makeOrgPackageFromNCBI in the R package AnnotationForge (Carlson and Pages 2017). Lists of upregulated genes from each contrast were analyzed with enrichGO and enrichKEGG in clusterProfiler v3.23 (Wu et al. 2021). Redundant GO terms were reduced with clusterProfiler's simplify function using a similarity cutoff of 0.75, and the top 50 enriched categories were visualized with emapplot. For COG annotation, the longest protein isoform from each gene was analyzed with eggNOG-mapper 6.0 (Hernández-Plaza et al. 2023). DEG lists were also submitted to KEGG Mapper (Kanehisa and Sato 2020) to reconstruct metabolic pathways.

**Curated nutrient provisioning and symbiont analyses.** Candidate nutrient-provisioning genes were curated from KEGG pathways, published studies of pea-aphid nutrition (Hansen and Moran 2011; Price et al. 2014; Feng et al. 2019; Smith and Moran 2020; Dial et al. 2022, 2023; Duncan et al. 2023), the NCBI *A. cooleyi* annotation (Dial et al. 2023), and previous reconstructions of the *Vallotia* and *Gillettellia* genomes (Dial et al. 2022). The host set included genes involved in nonessential amino acid synthesis and interconversion, nitrogen assimilation, host-complementing reactions for essential amino acid pathways, and candidate solute or amino-acid transporters. Symbiont sets included essential amino acid, vitamin, cofactor, precursor, and transporter genes. Expression of the host candidates was evaluated in bacteriome-versus-WBR and needle-versus-gall contrasts; symbiont candidates were evaluated from FPKM and differential-expression values. For the cumulative summary in Fig. 5E, transcriptional investment was calculated as the sum of absolute log2-fold-change values for the plotted significant genes, grouped by symbiont, pathway class, and direction of change. Symbiont genomes were annotated with Prokka v1.15.6 (Seemann 2014), eggNOG-mapper , and targeted HMMER searches (Eddy 2011). Symbiont DEGs were assigned to COG functional categories and summarized by feeding environment and fold-change class.

### SUPPLEMENTARY RESULTS

**Fine scale symbiosome ultrastructure.** High magnification TEM resolved a closely apposed, multilayered bacterial cell envelope separated from the host-derived symbiosomal membrane by an electron-lucent perisymbiont space (Supplementary Fig. S1A–C). This space contained numerous small vesicle-like membrane profiles, consistent with extensive membrane remodeling and potential vesicular trafficking at the host-symbiont interface. Panels A and C additionally captured the interface between bacteriocytes and adjacent sheath cells. Mitochondria were abundant within the sheath-cell cytoplasm and were also positioned close to symbiosomes within bacteriocytes. In panel A, the bacteriocyte cytoplasm contained numerous electron-dense particles consistent in size and appearance with free ribosomes or polyribosomes, whereas these particles were far less conspicuous in the neighboring sheath cell. Their prominence in this gall-feeder bacteriocyte is consistent with the enrichment of translation-related transcripts in gall-feeder bacteriomes, although particle identity and abundance were not independently verified.

**RNA-seq performance and sample structure.** To ensure that we could count transcripts from bacteriocytes and both symbionts, we needed to sequence at an appropriate depth that reflects differences in symbiont and host cell numbers and their coding capacity. We also needed to use a sequencing strategy that could capture both polyadenylated mRNAs from bacteriocytes and non-polyadenylated mRNAs from symbionts. After testing several methods, we arrived upon a method that employs a probe-free rRNA depletion technology that enzymatically removes overabundant reverse-transcribed cDNAs, enabling effective depletion of both insect and bacterial rRNA in our mixed samples regardless of polyadenylation status (Zymo Ribofree).

For the main experiment, we sequenced a total of 4.86 billion reads across 26 samples, with an average of 187 million reads per sample. Without depletion, rRNA-derived reads represented >90% of the libraries sequenced. After depletion, between 11 and 37% of reads mapped to rRNA genes (nuclear, mitochondrial, and symbiont) with an average of 23% across all samples, indicating that a reasonable amount of rRNAs had been removed while still capturing all the mRNAs present in the original samples (Fig 4, Supplementary Table S3). High rRNA depletion efficiency allowed for expression analysis of both *Vallotia* and the low-abundance symbiont *Gillettellia*, with an average of 9.1% (17,074,895) and 1.5% (2,847,188) of reads that mapping post-rRNA depletion per bacteriome sample, respectively. A total of 10,760 out of 15,100 genes (71.3%) in the annotated *A. cooleyi* genome were represented by mapped reads from the bacteriome tissue as calculated by the number of genes with 20 or more reads across replicates. A total of 903 out of 904 (99.9%) and 703 out of 708 (99.3%) genes were represented by reads mapping to *Vallotia* and *Gillettellia*, respectively. An average of 94.4% of total reads mapped to host and symbiont genomes, indicating a low level of contamination (Supplementary Table S3).

Principal-component analysis supported the major groupings used for differential expression analysis (Supplementary Fig. S2). For host expression, PC1 explained 53.92% of the variance and separated bacteriome from WBR samples, whereas PC2 explained 22.20% and separated gall- from needle-feeding samples within each tissue type. Symbiont expression profiles also separated by feeding environment: PC1 and PC2 explained 39.78% and 18.99% of the variance for *Vallotia*, respectively, and 44.85% and 16.83% for *Gillettellia*. Gall- and needle-associated samples formed non-overlapping clusters for both symbionts.

**A shared bacteriome transcriptional program across feeding environments.** The bacteriome-versus-WBR contrasts identified 5,686 differentially expressed host genes in needle feeders and 6,955 in gall feeders when the adjusted-P and 1.5-fold thresholds were applied. Among genes upregulated in bacteriomes, the needle set contained 2,188 genes and the gall set contained 2,265 genes (Supplementary Fig. S3A). A shared set of 1,360 genes represented 62.2% of the needle bacteriome-upregulated set and 60.0% of the gall set, leaving 828 needle-specific and 905 gall-specific genes. Thus, most genes upregulated in bacteriomes relative to WBR were shared between feeding environments.

KEGG analysis of the 1,360 shared genes revealed a core program centered on energy production, intracellular turnover, and intermediary metabolism (Supplementary Fig. S3B). Oxidative phosphorylation and lysosome biogenesis showed the largest gene ratios. Additional enriched pathways included glycolysis/gluconeogenesis, pyruvate metabolism, the citrate cycle, fatty-acid degradation, one-carbon metabolism, lipoic-acid metabolism, and pathways involving cysteine and methionine; glycine, serine, and threonine; alanine, aspartate, and glutamate; tyrosine; phenylalanine; and arginine. These results indicate that bacteriocyte specialization includes a broadly conserved metabolic and cellular-maintenance component in both host-plant environments.

**Bacteriome specialization within gall and needle feeders.** Separate enrichment analyses of genes upregulated in bacteriomes relative to WBR provided additional context for this shared program (Supplementary Fig. S4). In gall feeders, GO terms formed clusters associated with purine metabolism, energy metabolism, amino-acid and vitamin metabolism, and amino-acid and carboxylic-acid transport. KEGG enrichment included oxidative phosphorylation, carbon metabolism, cofactor biosynthesis, amino-acid biosynthesis, the citrate cycle, 2-oxocarboxylic-acid metabolism, pyruvate metabolism, cysteine and methionine metabolism, glycine/serine/threonine metabolism, and SNARE-mediated vesicular transport.

Needle-feeding bacteriomes showed overlapping enrichment for purine metabolism, carbohydrate and amino-acid metabolism, amino-acid transport, and energy production, together with a GO cluster related to symbiotic interactions (Supplementary Fig. S4). Enriched KEGG pathways included oxidative phosphorylation, carbon metabolism, cofactor and amino-acid biosynthesis, branched-chain amino-acid degradation, 2-oxocarboxylic-acid metabolism, cysteine and methionine metabolism, fatty-acid degradation, the citrate cycle, and lipoic-acid metabolism. Because each analysis compares bacteriomes with WBR within a feeding environment, differences in which terms appear among the displayed results are descriptive and should not be interpreted as a direct statistical comparison between gall and needle feeders.

**Tissue context of nutrient-related host and symbiont expression.** The predicted nutrient-provisioning repertoire was transcriptionally active in both partners (Supplementary Fig. S5). Retained symbiont genes spanning essential amino-acid, vitamin/cofactor, precursor, and transporter functions had readily detectable mean expression, commonly within the 100-5,000

FPKM range and in several cases above 5,000 FPKM. These included genes distributed across the partitioned pathways for tryptophan, lysine, methionine, threonine, isoleucine/valine, histidine, chorismate, arginine, riboflavin, lipoate, folate, pantothenate/CoA, biotin, DXP, and thiamine metabolism. The lysine-pathway gene dapD was among the highly expressed nutritional genes in *Vallotia*, whereas glnA and the glutamine-transporter ATPase gene glnQ were highly expressed in *Gillettellia* (Supplementary Tables S6 and S7).

Host genes involved in nonessential amino-acid synthesis and interconversion were generally enriched in bacteriomes relative to WBR in both feeding environments, as were many candidate amino-acid transporters (Supplementary Fig. S5C, D). Genome-wide volcano plots placed these curated genes within the broader host response (Supplementary Fig. S6). Amino-acid biosynthesis genes and candidate transporters were disproportionately located on the bacteriome-enriched side of both bacteriome-versus-WBR contrasts. In the direct needle-versus-gall bacteriome comparison, fewer curated genes showed large expression differences than in the tissue contrasts. Together, these patterns support a conserved bacteriocyte nutrient-processing program whose magnitude and individual components vary with feeding environment.

**Genome-wide symbiont expression patterns.** Genome-wide absolute expression was distributed broadly across functional categories in both symbionts (Supplementary Fig. S7). Within COG categories, both *Vallotia* and *Gillettellia* contained substantial fractions of genes with mean expression above 1,000 FPKM, and several categories contained genes above 5,000 FPKM. High-expression bins were prominent in translation, ribosomal structure, and biogenesis (COG J); transcription (COG K); and posttranslational modification, protein turnover, and chaperones (COG O), as well as in multiple metabolic categories. Category sizes differed substantially between the two genomes, but the within-category percentages showed that high expression was not restricted to the largest gene categories. This analysis is descriptive and is based only on mean FPKM; it is independent of differential-expression testing, fold-change thresholds, and adjusted P values.

At the gene level, cold-shock protein genes cspG in *Vallotia* and cspC in *Gillettellia* were among the most highly expressed genes. Other highly expressed transcription-associated genes included *cspD*, *nusG*, and *fis* in *Vallotia* and *hns* in *Gillettellia*. Both symbionts strongly expressed ribosomal-protein genes and the chaperonin-encoding *groS* and *groL*; *Vallotia* additionally showed high expression of *dnaK* and *htpG*. Several chaperonin genes exceeded mean FPKM values of 20,000 (Supplementary Tables S6 and S7). Both symbionts also highly expressed *acpP*, while *Vallotia* highly expressed *lpxC*, *sodA*, and *relE*, and *Gillettellia* highly expressed *bamE*, *sufB*, and *tusA*. These profiles emphasize constitutive investment in translation, RNA/protein homeostasis, envelope biogenesis, and cofactor maintenance across feeding environments.

**Functional composition of the direct bacteriome response to feeding environment.** COG classification provided a broad functional summary of host genes upregulated in the direct comparison between needle- and gall-feeding bacteriomes (Supplementary Fig. S8). The direct comparison identified 3,376 genes upregulated in needle-feeding bacteriomes and 1,683 genes upregulated in gall-feeding bacteriomes (Fig. 4B; Supplementary Fig. S8). Function unknown (COG S) was the largest category in both sets. Relative to the gall-upregulated set, the needle-upregulated set contained larger proportions of genes assigned to transcription (COG K), signal transduction (COG T), cell-cycle control and chromosome partitioning (COG D), chromatin structure and dynamics (COG B), cytoskeletal functions (COG Z), and posttranslational modification/protein turnover/chaperones (COG O).

The gall-upregulated set contained larger proportions of genes involved in carbohydrate transport and metabolism (COG G), amino-acid transport and metabolism (COG E), nucleotide transport and metabolism (COG F), coenzyme transport and metabolism (COG H), inorganic-ion transport and metabolism (COG P), secondary-metabolite biosynthesis and catabolism (COG Q), and defense mechanisms (COG V). Lipid transport and metabolism (COG I) was similarly represented in both sets. These distributions complement the main-text GO and KEGG analyses by showing that the needle-associated response is weighted toward regulatory and cellular-process functions, whereas the gall-associated response contains a larger proportional contribution from metabolic functions.

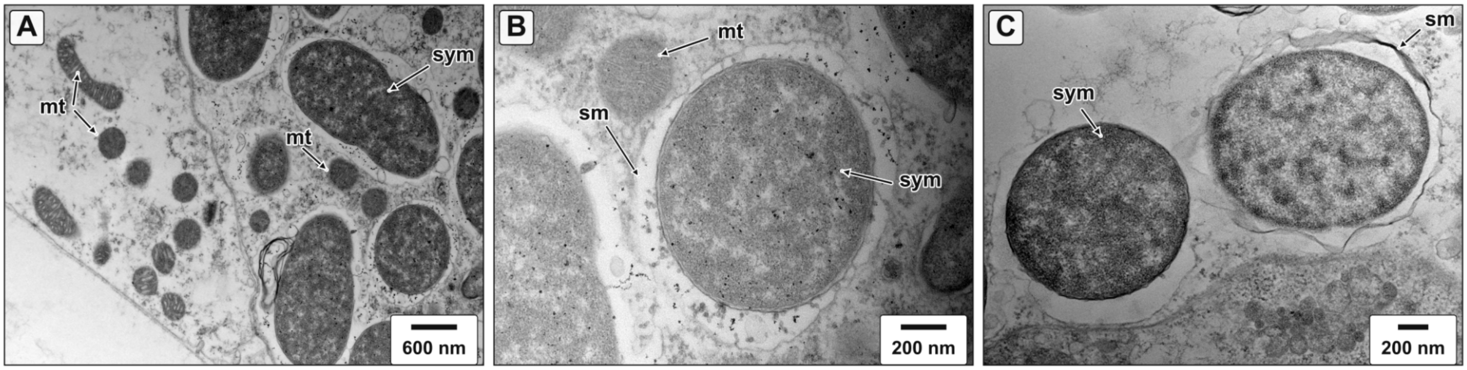


Supplementary Figure S1. Fine-scale ultrastructure of symbiont-containing bacteriocytes and surrounding sheath cells in *A. cooleyi*. (A) Interface between a symbiont-containing bacteriocyte and an adjacent sheath cell. Mitochondria are abundant within the sheath cell cytoplasm and also occur close to symbiosomes within the bacteriocyte. Numerous electron-dense, ribosome-like particles are visible in the bacteriocyte cytoplasm but are less conspicuous in the adjacent sheath cell. (B, C) Higher-magnification views resolve the closely apposed bacterial cell envelope and the more widely separated host-derived symbiosomal membrane, with an electron-lucent perisymbiont space between them. Small vesicle-like membrane profiles within this space are consistent with membrane remodeling and potential vesicle-mediated exchange at the host-symbiont interface. Panels A and C also show portions of the bacteriocyte-sheath-cell boundary. The identification of ribosome- and vesicle-like profiles is based on morphology. sym, symbiont; sm, symbiosomal membrane; mt, mitochondrion.

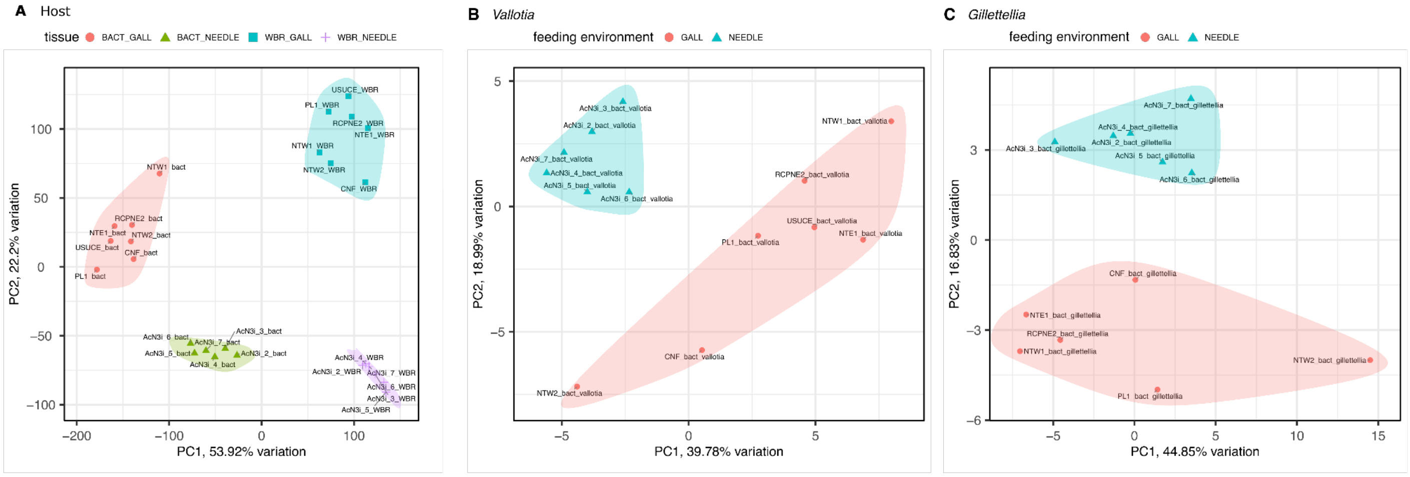


Supplementary Figure S2. Principal-component analysis of host and symbiont RNA-seq expression profiles. Principal-component analyses were performed separately using normalized expression profiles from the host, *Vallotia*, and *Gillettellia*. (A) Host expression profiles from bacteriome and whole-body remainder samples collected from gall- and needle-feeding adelgids. (B) *Vallotia* expression profiles from bacteriome samples. (C) *Gillettellia* expression profiles from bacteriome samples. Each point represents an RNA-seq library from an independent host-tree biological replicate; labels indicate sample identifiers, and shaded regions enclose samples belonging to the same group. BACT, bacteriome; WBR, whole-body remainder.

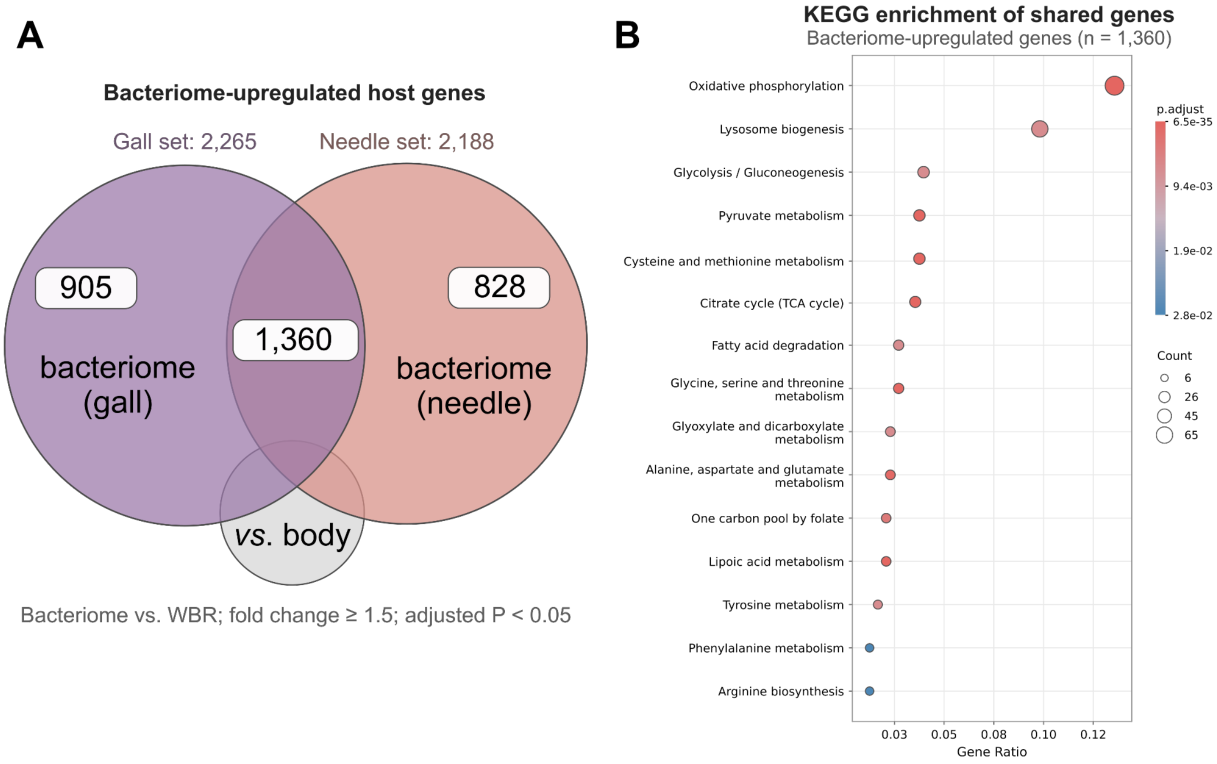


Supplementary Figure S3. Shared host transcriptional specialization of bacteriomes across feeding environments. (A) Overlap between host genes upregulated in bacteriomes relative to whole-body remainders in gall and needle feeders. Of 2,265 bacteriome-upregulated genes in gall feeders and 2,188 in needle feeders as compared to their respective whole body remainders, 1,360 were shared between feeding environments; 905 were unique to the gall comparison and 828 were unique to the needle comparison. The gray “vs. body” circle indicates that both colored gene sets were obtained from bacteriome-versus-whole-body-remainder contrasts and does not represent an additional gene set in the overlap calculation. (B) KEGG pathway enrichment among the 1,360 shared genes. The horizontal axis shows GeneRatio, the proportion of input genes associated with each pathway; point size represents the number of genes, and color represents the adjusted enrichment p-value.

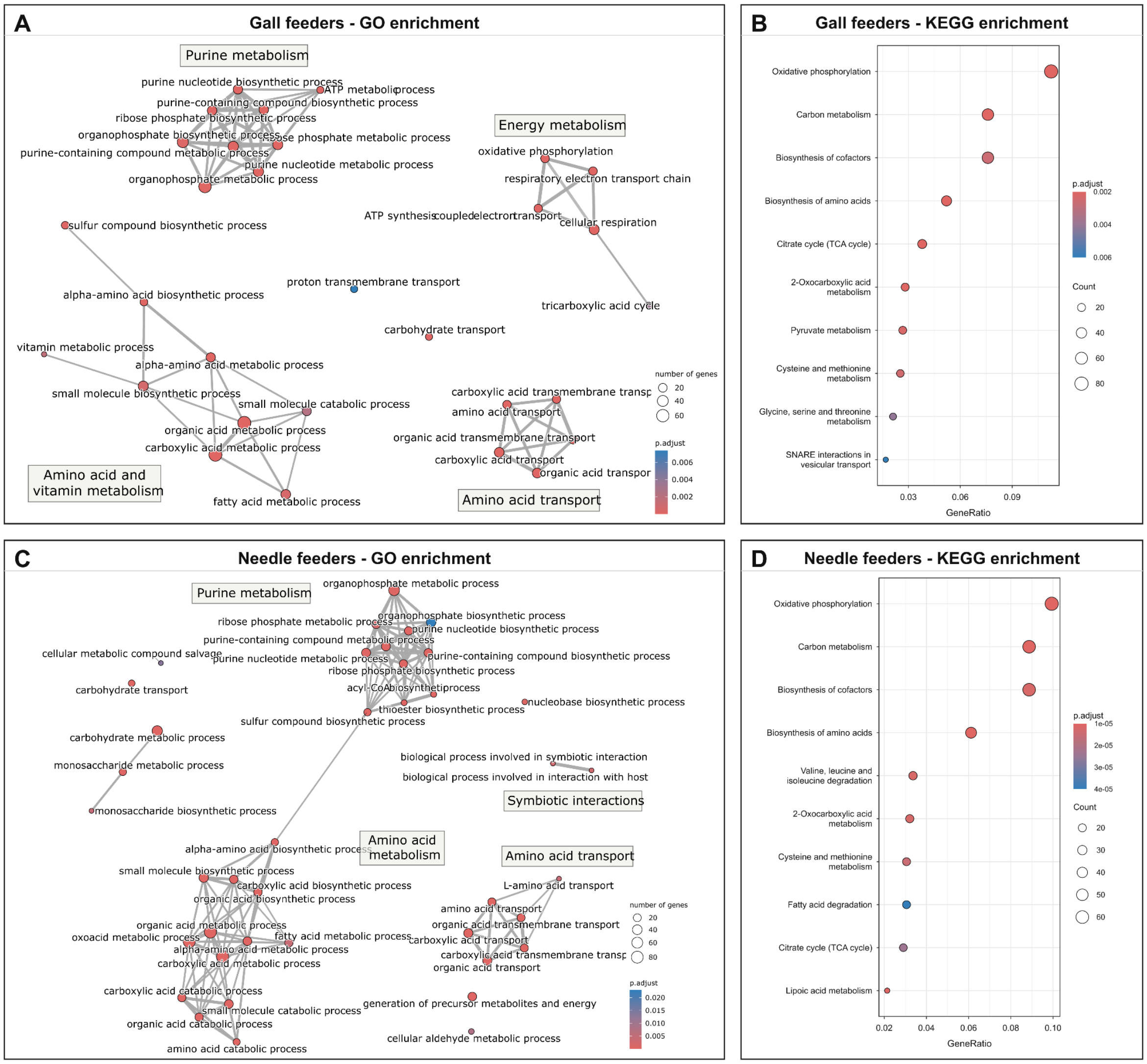


Supplementary Figure S4. Functional enrichment of host genes upregulated in bacteriomes relative to whole-body remainders. (A) Enrichment map of GO biological process terms for gall feeders (n=2,265). Nodes represent enriched terms, node size represents the number of associated genes, and node color represents the adjusted enrichment P-value. Edges connect terms sharing genes, with edge width indicating their degree of similarity. Labeled boxes summarize prominent functional clusters. (B) KEGG pathway enrichment for gall feeders. (C) Enrichment map of GO biological process terms for needle feeders (n=2,188). (D) KEGG pathway enrichment for needle feeders.

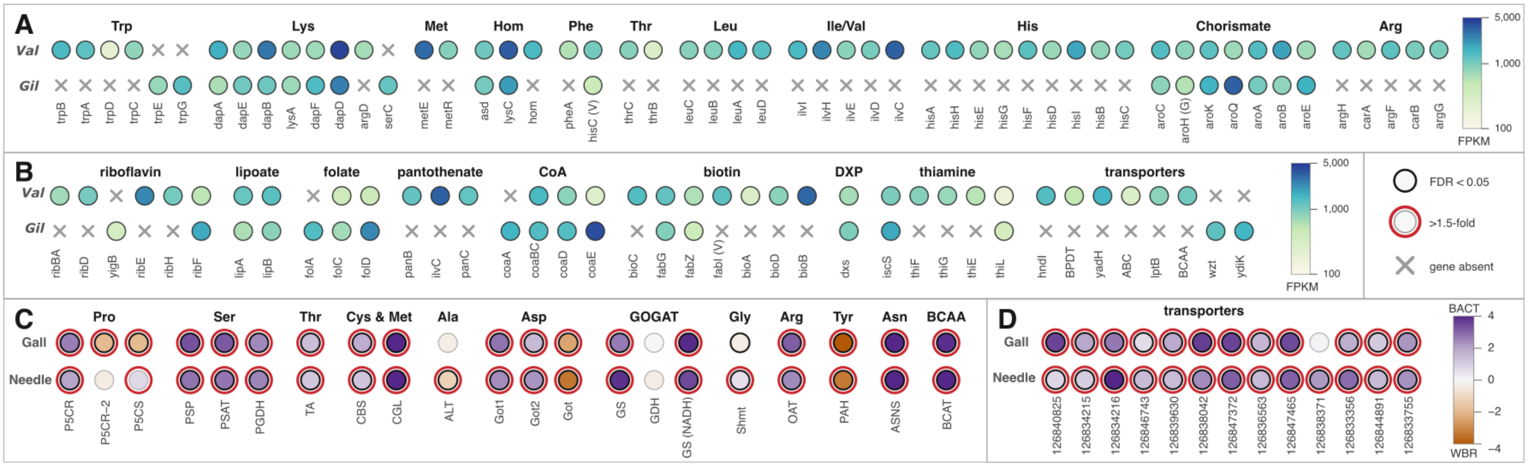


Supplementary Figure S5. Expression of host and symbiont genes contributing to nutrient metabolism and transport. (A, B) Mean absolute expression of curated *Vallotia* and *Gillettellia* genes across bacteriome RNA-seq libraries, measured in fragments per kilobase of transcript per million mapped reads (FPKM). Genes are grouped by their predicted contributions to essential amino acid and precursor biosynthesis (A) or vitamin, cofactor, and transporter functions (B). Circle color represents mean FPKM; gray crosses indicate genes absent from the corresponding symbiont genome. (C) Host genes involved in amino-acid biosynthesis, interconversion, and nitrogen assimilation. (D) Host amino-acid and solute transporters; complete transporter annotations are provided in Supplementary Table S5. In panels C and D, circle color represents the host $\log_2$ fold change between bacteriome and whole-body remainder samples within each feeding environment. Positive purple values indicate higher expression in bacteriomes, whereas negative brown values indicate higher expression in whole-body remainders; values are clipped at $\pm 4$ for visualization. Black rings indicate $FDR < 0.05$, and outer crimson rings identify genes also exceeding an absolute 1.5-fold change. BACT, bacteriome, WBR, whole body remainder.

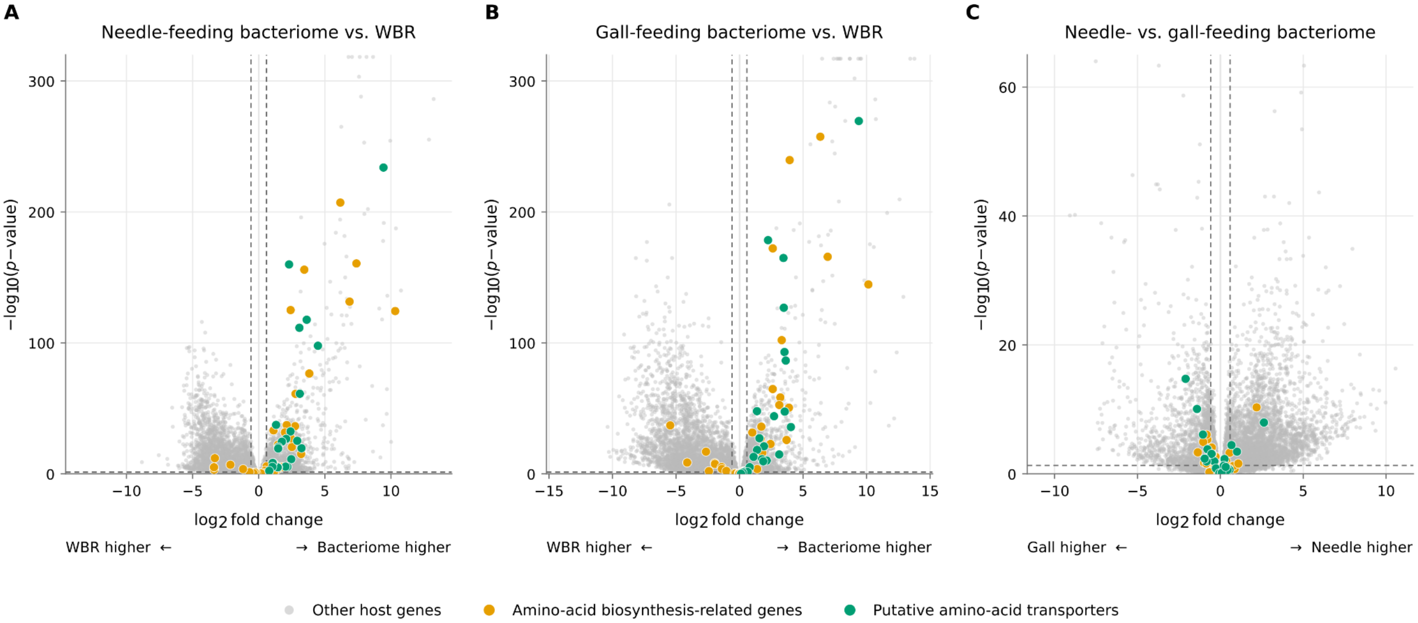



Supplementary Figure S6. Genome-wide differential expression of host amino acid biosynthesis genes and amino acid transporters. Volcano plots show host differential expression for (A) needle-feeding bacteriomes versus corresponding whole-body remainders, (B) gall-feeding bacteriomes versus corresponding whole-body remainders, and (C) needle- versus gall-feeding bacteriomes. Curated amino-acid biosynthesis and interconversion genes are highlighted in orange, candidate amino-acid transporters in green, and all other tested host genes in gray. Dashed vertical lines mark zero and an absolute 1.5-fold-change threshold; the horizontal dashed line marks nominal $P = 0.05$ on the plotted $-\log_{10}(P)$ scale.

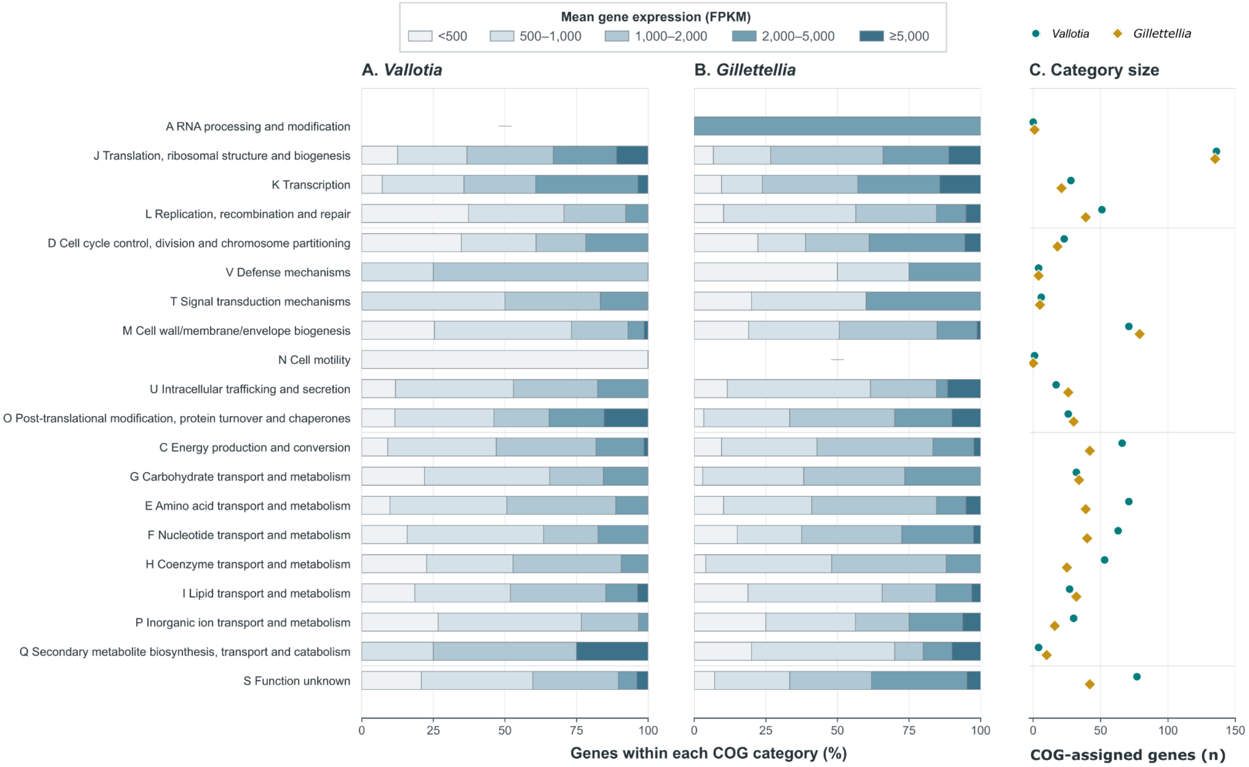


Supplementary Figure S7. Genome-wide absolute expression of symbiont genes by COG functional category. Mean gene expression was calculated in fragments per kilobase of transcript per million mapped reads (FPKM) across bacteriome RNA-seq libraries for all *Vallotia* and *Gillettellia* genes with available COG assignments. (A, B) Within-category expression distributions for *Vallotia* and *Gillettellia*, respectively. Each stacked bar shows the percentage of genes in that COG category with mean expression <500, 500–1,000, 1,000–2,000, 2,000–5,000, or ≥5,000 FPKM. The denominator for each bar is the total number of genes assigned to that category in the corresponding symbiont. Categories without annotated genes are indicated by a dash. (C) Number of COG-assigned genes in each category for *Vallotia* and *Gillettellia*.

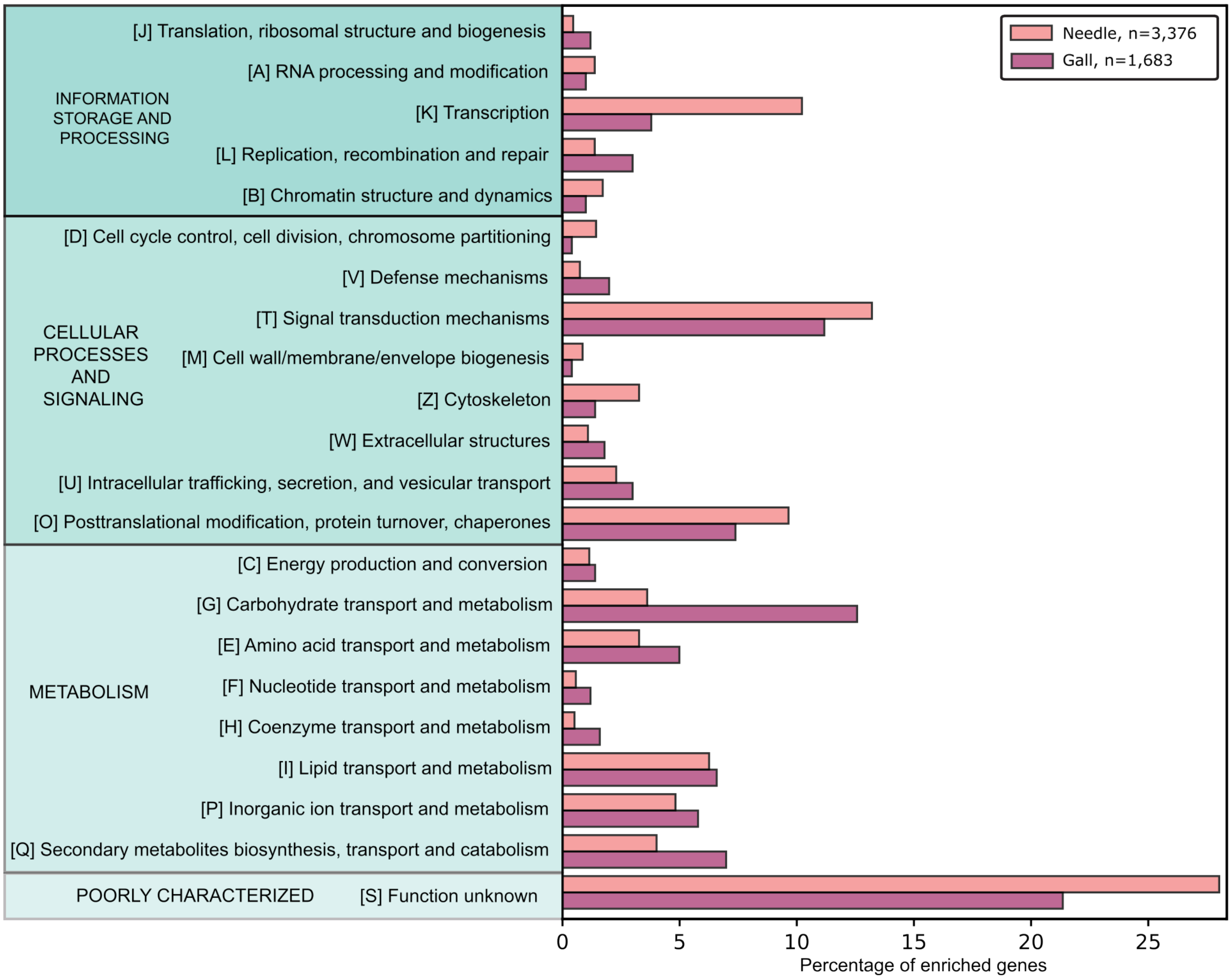


Supplementary Figure S8. COG functional distributions of host genes differentially expressed between needle- and gall-feeding bacteriomes (DESeq2-adjusted $P < 0.05$; absolute fold change $\geq 1.5$). Bars show the percentages of COG-assigned host genes upregulated in needle- or gall-feeding bacteriomes assigned to each functional category. Percentages were calculated independently within each gene set using the total number of COG-assigned genes in that set as the denominator.

### REFERENCES



Ahern, Robert G., David J. Hawthorne, and Michael J. Raupp. 2009. “Phylogeography of a Specialist Insect, *Adelges Cooleyi* : Historical and Contemporary Processes Shape the Distribution of Population Genetic Variation.” *Molecular Ecology* 18 (2): 343–56. https://doi.org/10.1111/j.1365-294X.2008.04034.x.

Andrews, Simon. 2010. *FastQC: A Quality Control Tool for High Throughput Sequence Data*. Released. https://www.bioinformatics.babraham.ac.uk/projects/fastqc/.

Bolger, Anthony M., Marc Lohse, and Bjoern Usadel. 2014. “Trimmomatic: A Flexible Trimmer for Illumina Sequence Data.” *Bioinformatics* 30 (15): 2114–20. https://doi.org/10.1093/bioinformatics/btu170.

Carlson, Marc, and Herve Pages. 2017. *AnnotationForge*. Bioconductor, released. https://doi.org/10.18129/B9.BIOC.ANNOTATIONFORGE.

Dial, Dustin T., Kathryn M. Weglarz, Akintunde O. Aremu, et al. 2022a. “Transitional Genomes and Nutritional Role Reversals Identified for Dual Symbionts of Adelgids (Aphidoidea: Adelgidae).” *The ISME Journal* 16 (3): 642–54. https://doi.org/10.1038/s41396-021-01102-w.

Dial, Dustin T., Kathryn M. Weglarz, Bryan M. T. Brunet, Nathan P. Havill, Carol D. Von Dohlen, and Gaelen R. Burke. 2023. “Whole-Genome Sequence of the Cooley Spruce Gall Adelgid, *Adelges Cooleyi* (Hemiptera: Sternorrhyncha: Adelgidae).” *G3: Genes, Genomes, Genetics* 14 (1): jkad224. https://doi.org/10.1093/g3journal/jkad224.

Duncan, Rebecca P., Catriona M. H. Anderson, David T. Thwaites, Charles W. Luetje, and Alex C. C. Wilson. 2023. “Co-Option of a Conserved Host Glutamine Transporter Facilitates Aphid/ *Buchnera* Metabolic Integration.” *Proceedings of the National Academy of Sciences* 120 (43): e2308448120. https://doi.org/10.1073/pnas.2308448120.

Eddy, Sean R. 2011. “Accelerated Profile HMM Searches.” *PLoS Computational Biology* 7 (10): e1002195. https://doi.org/10.1371/journal.pcbi.1002195.

Feng, Honglin, Noel Edwards, Catriona M. H. Anderson, et al. 2019. “Trading Amino Acids at the Aphid– *Buchnera* Symbiotic Interface.” *Proceedings of the National Academy of Sciences* 116 (32): 16003–11. https://doi.org/10.1073/pnas.1906223116.

Hansen, Allison K., and Nancy A. Moran. 2011. “Aphid Genome Expression Reveals Host–Symbiont Cooperation in the Production of Amino Acids.” *Proceedings of the National Academy of Sciences* 108 (7): 2849–54. https://doi.org/10.1073/pnas.1013465108.

Hernández-Plaza, Ana, Damian Szklarczyk, Jorge Botas, et al. 2023. “eggNOG 6.0: Enabling Comparative Genomics across 12 535 Organisms.” *Nucleic Acids Research* 51 (D1): D389–94. https://doi.org/10.1093/nar/gkac1022.

Kanehisa, Minoru, and Yoko Sato. 2020. “KEGG Mapper for Inferring Cellular Functions from Protein Sequences.” *Protein Science* 29 (1): 28–35. https://doi.org/10.1002/pro.3711.

Kim, Daehwan, Joseph M. Paggi, Chanhee Park, Christopher Bennett, and Steven L. Salzberg. 2019. “Graph-Based Genome Alignment and Genotyping with HISAT2 and HISAT-Genotype.” *Nature Biotechnology* 37 (8): 907–15. https://doi.org/10.1038/s41587-019-0201-4.

Li, Heng, Bob Handsaker, Alec Wysoker, et al. 2009. “The Sequence Alignment/Map Format and SAMtools.” *Bioinformatics* 25 (16): 2078–79. https://doi.org/10.1093/bioinformatics/btp352.

Liao, Yang, Gordon K. Smyth, and Wei Shi. 2014. “featureCounts: An Efficient General Purpose Program for Assigning Sequence Reads to Genomic Features.” *Bioinformatics* 30 (7): 923–30. https://doi.org/10.1093/bioinformatics/btt656.

Love, Michael I., Wolfgang Huber, and Simon Anders. 2014. “Moderated Estimation of Fold Change and Dispersion for RNA-Seq Data with DESeq2.” *Genome Biology* 15 (12): 550. https://doi.org/10.1186/s13059-014-0550-8.

Pers, Daniel, and Allison K. Hansen. 2021. “The Boom and Bust of the Aphid’s Essential Amino Acid Metabolism across Nymphal Development.” *G3 Genes|Genomes|Genetics* 11 (9): jkab115. https://doi.org/10.1093/g3journal/jkab115.

Price, Daniel R. G., Honglin Feng, James D. Baker, Selvan Bavan, Charles W. Luetje, and Alex C. C. Wilson. 2014. “Aphid Amino Acid Transporter Regulates Glutamine Supply to Intracellular Bacterial Symbionts.” *Proceedings of the National Academy of Sciences* 111 (1): 320–25. https://doi.org/10.1073/pnas.1306068111.

Quinlan, Aaron R., and Ira M. Hall. 2010. “BEDTools: A Flexible Suite of Utilities for Comparing Genomic Features.” *Bioinformatics* 26 (6): 841–42. https://doi.org/10.1093/bioinformatics/btq033.

R Core Team. 2024. *R: A Language and Environment for Statistical Computing*. R Foundation for Statistical Computing, released. https://www.R-project.org/.

Rozen, Steve, and Helen Skaletsky. 1999. “Primer3 on the WWW for General Users and for Biologist Programmers.” In *Bioinformatics Methods and Protocols*, by Stephen Misener and Stephen A. Krawetz, vol. 132. Humana Press. https://doi.org/10.1385/1-59259-192-2:365.

Seemann, Torsten. 2014. “Prokka: Rapid Prokaryotic Genome Annotation.” *Bioinformatics* 30 (14): 2068–69. https://doi.org/10.1093/bioinformatics/btu153.

Simonet, Pierre, Karen Gaget, Séverine Balmand, et al. 2018. “Bacteriocyte Cell Death in the Pea Aphid/ *Buchnera* Symbiotic System.” *Proceedings of the National Academy of Sciences* 115 (8): E1819–28. https://doi.org/10.1073/pnas.1720237115.

Smith, Thomas E., and Nancy A. Moran. 2020. “Coordination of Host and Symbiont Gene Expression Reveals a Metabolic Tug-of-War between Aphids and *Buchnera*.” *Proceedings of the National Academy of Sciences* 117 (4): 2113–21. https://doi.org/10.1073/pnas.1916748117.

Vogel, Kevin J., and Nancy A. Moran. 2011. “Effect of Host Genotype on Symbiont Titer in the Aphid—Buchnera Symbiosis.” *Insects* 2 (3): 423–34. https://doi.org/10.3390/insects2030423.

Wu, Tianzhi, Erqiang Hu, Shuangbin Xu, et al. 2021. “clusterProfiler 4.0: A Universal Enrichment Tool for Interpreting Omics Data.” *The Innovation* 2 (3): 100141. https://doi.org/10.1016/j.xinn.2021.100141.
